# Structural hubs for diagnosis, peripheral regions for recovery: differentiable whole-brain modeling in Alzheimer’s disease

**DOI:** 10.64898/2026.12.23.775798

**Authors:** Facundo Roffet, Guillermo Montaña-Valverde, Gustavo Deco, Claudio Delrieux, Gustavo Patow, the Alzheimer’s Disease Neuroimaging Initiative

## Abstract

Non-invasive brain stimulation holds promise for Alzheimer’s disease, but whether the most affected regions are also the best places to intervene remains unknown. Whole-brain models could address this question but typically average away differences between regions and individuals. Here, we used gradient-based optimization to fit these models to each individual’s static and dynamic functional connectivity. In healthy young adults, the resulting models outperformed group-level and homogeneous ones, including on held-out data, and encoded cognitive state. Across the clinical spectrum of Alzheimer’s disease, model parameters distinguished patients from controls and tracked cognitive decline, most strongly in highly connected hubs. The gradients also identified *in silico* perturbations that brought patients’ simulated dynamics closer to individual healthy controls, outperforming random and disease-directed alternatives. These perturbations drew their leverage from weakly connected regions rather than from the hubs most altered by the disease. We propose these regions as candidate stimulation targets for interventional validation.

## Introduction

Alzheimer’s disease (AD) and related dementias remain a central challenge in translational neuroscience. Diagnosis still relies largely on neuropsychological assessment, and available neuroimaging biomarkers are mostly descriptive: structural and functional connectivity matrices identify *where* the brain has changed, but say little about *why* these changes arise or *how* they might be counteracted. Functional connectivity statistically summarizes co-activation between regions; it does not model the local dynamics that produced it, nor does it offer a native mechanism for asking counterfactual questions. This limitation bears directly on non-invasive neuromodulatory interventions, such as repetitive transcranial magnetic stimulation (rTMS) and transcranial pulse stimulation (TPS), which require choosing where in the brain to intervene^1–6^. In current practice, targets are selected for their anatomical accessibility and documented involvement in cognitive symptoms, chief among them the dorsolateral prefrontal cortex and the precuneus^7–9^, rather than from an individualized model of network dynamics. Many of these choices assume that the regions most affected by the disease are also the best places to intervene; in AD, disease-related alterations preferentially affect highly connected hub regions^10,11^. However, whether these are also the regions through which network dynamics can be most effectively shifted toward a healthy-like state remains an open question.

Whole-brain computational models offer a route to address this question. These models couple low-dimensional dynamical units, most often the normal form of a supercritical Hopf bifurcation, through an empirical structural connectome, generating synthetic blood-oxygen-level-dependent (BOLD) signals whose statistics can be fitted to empirical data^12,13^. The fitted region-specific bifurcation parameters summarize the effective local dynamics of each region, and because these dynamics can be modified at will, the models can serve as a “digital scalpel”^14^: a means of testing where an intervention would shift network dynamics before it is attempted in a real patient^15^. Historically, however, whole-brain modeling has simplified this problem along two axes, enforcing spatial homogeneity across regions and deriving a single parameter set for an entire group, even though both regional heterogeneity and individualization have been shown to produce richer and more faithful models^16–21^. In AD, models informed by individual or regional data have related local parameters, amyloid-*β* and tau, to cognition and to altered dynamics^22–25^, but perturbation studies still reflect these simplifications. Candidate stimulation sites have been identified by exhaustively perturbing bilateral pairs of regions in group-level models and scoring the result against the healthy group^26^, by perturbing models individualized only in their global parameters against the mean dynamics of healthy controls^27^, and by comparing a small set of predefined stimulation montages in neural mass models coupled via individual magnetoencephalography-derived functional connectivity^28^. *In silico* intervention on models that are both regionally heterogeneous and fitted to each patient, judged against individual healthy references rather than group averages, has yet to be established.

This gap is partly technical. Fitting a separate parameter for every region of every subject creates high-dimensional problems that grid searches cannot explore, and that earlier work has addressed with evolutionary or heuristic strategies, proxy features, or high-performance computing^20,29^. Gradient-based optimization, the workhorse of modern machine learning, scales to such problems, but it requires every comparison between simulated and empirical data to provide an informative gradient. The distance conventionally used to compare distributions of dynamic connectivity does not. Early differentiable models of individual subjects were fitted to static connectivity alone^30^, whereas more recent frameworks incorporate dynamic connectivity either through surrogate losses^31^ or, in concurrent work on population-averaged data, through a distance that integrates differences across the entire distribution^32^. Here, we used a closely related distance from optimal transport theory^33^ to fit both static and dynamic connectivity for every region of each individual. Differentiability has a second, less obvious benefit: the same gradients that fit a patient’s model, when evaluated against the data of a healthy individual, show which regions the fit is most sensitive to and in which direction their dynamics should change to approach healthy-like activity. Target selection then becomes a guided, patient-specific computation rather than an exhaustive search.

In this work, we developed a differentiable pipeline that fits regionally heterogeneous Hopf models to the static and dynamic connectivity of each individual, and applied it to two datasets. We first used healthy young adults from the Human Connectome Project (HCP) as a normative benchmark. In them we measured, separately and in combination, how much regional heterogeneity and individualization improve the fit to both observables, including on held-out data, and tested whether the fitted parameters retain information about cognitive state. We then applied the framework to healthy controls and patients across the clinical AD spectrum from the Alzheimer’s Disease Neuroimaging Initiative (ADNI) to address three questions. Do the fitted parameters track diagnosis and the severity of cognitive decline? Can gradient-guided perturbations shift each patient’s model toward the dynamics of healthy individuals? And do the regions that best reveal the disease coincide with those that offer the most leverage for recovery?

## Results

We modeled each subject’s brain as 80 cortical and subcortical regions (DK80 atlas), each following the normal form of a supercritical Hopf bifurcation. A regional bifurcation parameter (*a* _*j*_) sets whether a region operates in a noise-driven subcritical regime (*a* _*j*_ *<* 0) or in an oscillatory supercritical one (*a* _*j*_ *>* 0). Regions are coupled through an empirical structural connectivity matrix derived from diffusion-weighted imaging, scaled by a global coupling factor (*G*), and the coupled system generates synthetic BOLD signals. We fitted the bifurcation parameters and the global coupling factor by minimizing a composite loss that scores the match to both static functional connectivity (FC) and temporal FC dynamics (FCD) of empirical neuroimaging data. In the HCP dataset, we used the fitted parameters to decode cognitive states. In the ADNI dataset, we tracked their alterations along the continuum of cognitive decline, related them to neuropsychological scores, and used them for *in silico* perturbations. The methodology and downstream analyses are summarized in Fig. 1.

**Figure 1.**
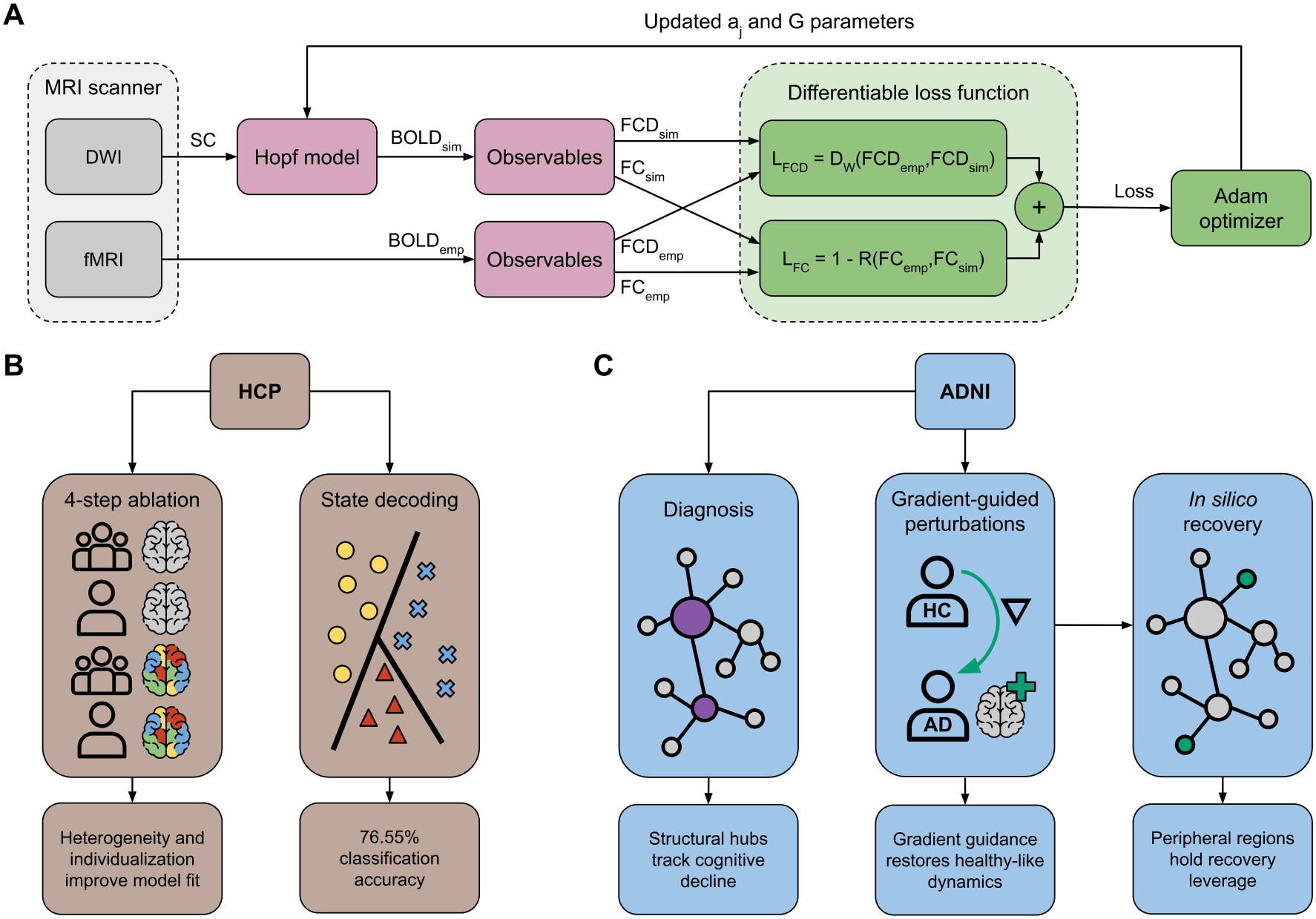
Overview of the differentiable whole-brain modeling framework and study design. (A) Structural connectivity (SC) is derived from diffusion-weighted imaging (DWI) and used to couple regional Hopf oscillators; the resulting simulated BOLD signal (BOLD_sim_) for each subject is compared against its empirical, fMRI-derived BOLD signal (BOLD_emp_). Static (FC) and dynamic (FCD) observables computed from both signals are combined into a composite loss, which the Adam optimizer uses to iteratively update the regional bifurcation parameters (*a* _*j*_) and the global coupling factor (*G*). (B) The framework was first validated on the Human Connectome Project (HCP) dataset via a four-step ablation and a classification of cognitive states. Heterogeneous, individually fitted models better reproduced empirical data, including held-out data, while retaining decodable information about cognitive state. (C) The framework was then applied to the Alzheimer’s Disease Neuroimaging Initiative (ADNI) dataset. Group comparisons and clinical correlations identified a diagnostic core concentrated in structural hubs, whereas gradient-guided *in silico* perturbations, which move each patient’s model toward individually matched healthy controls, identified a non-overlapping recovery core of weakly connected cortical regions.

### Heterogeneous, individually fitted models best reproduce empirical data

Using resting-state data from the HCP dataset, we compared four optimization strategies of increasing complexity, scoring them by their mean loss against each subject’s own data (the lower the better). As a baseline, we followed standard practice in the literature, fixing the bifurcation parameter of every node at *a* _*j*_ =− 0.02 and sweeping *G* to fit the FC and/or FCD characteristics of the entire group^16,34^. This reached a group loss of 0.851, but the same parameters gave a mean individual loss of 1.013.

Strategy 1 kept the model homogeneous (*a* _*j*_ = *A* for all nodes) and the fit at group level, but searched *A* jointly with *G*. The group loss fell to 0.595 and the mean individual loss to 0.876. Strategy 2 kept the two parameters but ran a separate grid search for each subject, bringing the mean individual loss down to 0.827. Strategy 3 returned to a group-level fit but let the bifurcation parameter vary across the 80 regions. An 81-parameter grid search is not computationally feasible, so we used the gradient-based Adam optimizer, initialized at the optimum of strategy 1. The group loss dropped to 0.388, yet these parameters gave a mean individual loss of 0.726. Strategy 4 combined regional heterogeneity with individual fitting: starting from the group-level parameters of strategy 3, Adam optimized all 81 parameters separately for each subject. It reached the lowest mean individual loss of any strategy, 0.496. Optimization converged consistently across all groups, as the composite loss decreased monotonically, while parameter update norms rose and then decayed toward zero in the final iterations (Supplementary Fig. 1). The estimates were also robust against the stochastic noise component of the model. In a representative subsample of 12 subjects, two independent random seeds gave closely agreeing subject-specific deviations (R = 0.985, RMSE = 0.021) with negligible bias in Bland–Altman analysis (mean difference =−0.001; 95% limits of agreement [*−*0.044, 0.044]; Supplementary Fig. 2).

As illustrated in Fig. 2A, each added layer of complexity improved the fit to empirical FC and FCD. When comparing individual-level loss distributions, all stepwise improvements between consecutive strategies were statistically significant (paired Wilcoxon signed-rank tests), with substantial effect sizes of *d* = 1.223 (strategy 1 vs. baseline; *p* = 3.16 *×* 10^*−*160^), *d* = 0.517 (strategy 2 vs. strategy 1; *p* = 1.05 *×* 10^*−*95^), *d* = 0.932 (strategy 3 vs. strategy 2; *p* = 1.81 *×* 10^*−*115^), and *d* = 2.095 (strategy 4 vs. strategy 3; *p* = 2.60 *×* 10^*−*160^). Decomposing the composite loss into its constituent terms (Supplementary Fig. 3) revealed that regional heterogeneity primarily reduced FC error, while individual-level optimization drove FCD error reduction.

**Figure 2.**
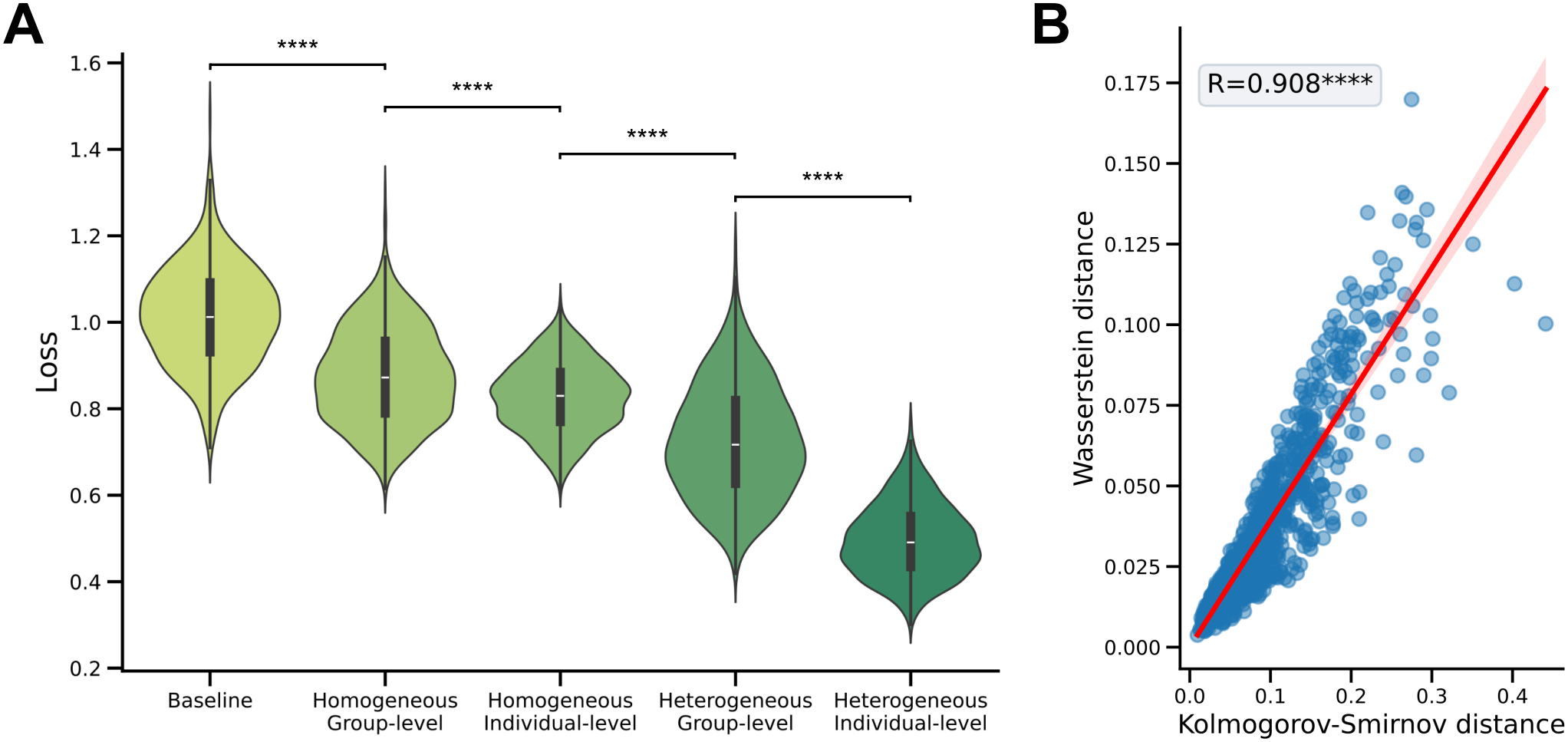
Comparison of model optimization strategies. (A) Violin plots of the individual-level loss distributions of the HCP resting-state subjects (*n* = 970) across the baseline and four optimization strategies. The loss value quantifies the discrepancy between the empirical and simulated static (FC) and dynamic (FCD) functional connectivity, with lower values indicating a better fit. Inner box plots are for the median and interquartile range. Brackets indicate paired Wilcoxon signed-rank tests between consecutive strategies. (B) Scatter plot comparing the Kolmogorov–Smirnov and Wasserstein distances computed from the heterogeneous individual-level fits (strategy 4). Each point represents one subject; the red line indicates the least-squares linear fit, with the shaded band showing its 95% confidence interval, and *R* denotes Pearson’s correlation coefficient. Statistical significance is indicated by **** for *p <* 0.0001.

To assess out-of-sample generalization, the fitted parameters were also scored against the held-out segment of each subject’s scan. Mean losses increased most for the individually fitted strategies (strategy 2: 0.827 to 0.906; strategy 4: 0.496 to 0.664), whereas group-level fits changed little (baseline: 1.013 to 1.028; strategy 1: 0.876 to 0.912; strategy 3: 0.726 to 0.730), signaling that individual fits partly adapt to segment-specific fluctuations. Nevertheless, strategy 4 remained the best-performing approach out of sample (0.664 vs. 0.730 for strategy 3; *d* = 0.520, *p* = 1.42 *×* 10^*−*59^). Relative to the mean within-subject benchmark (0.451), i.e., the loss between two independent segments of each subject’s own recording, strategy 4 closed 92% of the gap to the baseline in sample and 63% out of sample. We therefore used strategy 4 for all subsequent analyses.

Because our loss replaces the conventional Kolmogorov–Smirnov distance with the Wasserstein distance (see “Loss function for model fitting” in Methods), we checked how closely the two agree. Across the strategy 4 fits, they were strongly correlated (*R* = 0.908, *p* = 2.29 *×* 10^*−*367^; Fig. 2B), so the differentiable Wasserstein distance serves as a functionally comparable alternative for assessing empirical connectivity dynamics.

### Bifurcation parameters decode cognitive states

With strategy 4 established as the optimal modeling approach, we extended this heterogeneous, individual-level optimization to each of the seven cognitive task conditions in the HCP dataset. For consistency, we initialized the optimization algorithm for all task groups using the same group-level resting-state parameters obtained previously for strategy 3.

We next tested whether the optimized parameters retain information about cognitive state, using a multivariate classification analysis to decode each participant’s condition from their 80 regional bifurcation parameters with a linear Support Vector Machine (SVM). The classifier separated cognitive states with an average accuracy of 74.55% *±* 0.81% under subject-wise stratified 5-fold cross-validation and generalized well to the held-out test set with an accuracy of 76.55%. We confirmed statistical significance against a label-permuting null model (200 permutations), which gave an empirical chance baseline accuracy of 12.50% *±* 0.50% (*p* = 4.98 *×*10^*−*3^). For comparison, an SVM trained on the full upper-triangular static FC (3,160 features) achieved higher accuracy (cross-validation: 90.16% *±* 0.45%; test: 91.82%). Nevertheless, the low-dimensional 80-parameter dynamical profile preserved substantial state-specific information despite a nearly 40-fold feature compression, while providing more interpretability. Supplementary Fig. 4 presents the confusion matrix detailing the true vs. predicted labels on the test set, showing that the resting state was identified with the highest accuracy (96.39%; 7 of 194 misclassified), whereas the gambling task was the most frequently confused (54.12%).

### A diagnostic core that tracks cognitive decline

Turning from healthy cognition to neurodegenerative pathology, we shifted our attention to the ADNI dataset. We applied the individual-level optimization framework, initializing the healthy control (HC), mild cognitive impairment (MCI), and Alzheimer’s disease (AD) groups from the group-level fit of the healthy controls.

Bifurcation parameters differed between diagnostic groups (ANCOVA with age and sex as covariates) in 26 of the 80 regions for HC versus MCI and in 22 for HC versus AD. The ANCOVA-adjusted effect sizes of these diagnostic differences consistently exceeded the conventional small-effect threshold of | *d* | = 0.2, and most exceeded the medium-sized effect of 0.5. No region differed significantly between MCI and AD, yet absolute HC–AD effects were greater than HC–MCI effects in most regions (52 of 80). This null result may reflect limited statistical power (41 subjects for AD, 97 for MCI, and 161 for HC) rather than true equivalence between MCI and AD.

Building on these group-level differences, we investigated whether model parameters track continuous cognitive decline by correlating them with two widely used neuropsychological assessments: the MoCA, a rapid screening tool, and the 13-item ADAS-Cog, a comprehensive clinical evaluation of cognitive severity. Controlling for age and sex, 13 regions correlated significantly with MoCA and 17 with ADAS-Cog-13.

Seven regions met all four criteria, differing in both group comparisons and correlating with both clinical scores (Table 1); we refer to them as the diagnostic core. Their parameters therefore both separate diagnostic categories and offer a proxy for the severity of cognitive decline along the clinical spectrum.

**Table 1.** Group differences and clinical correlations of the diagnostic core regions in the ADNI dataset.

| Region | Differences between groups<br>(Cohen’s *d*) |  | Neuropsychological tests<br>(Partial Spearman *ρ*) |  |
|  | HC–MCI pair | HC–AD pair | MoCA | ADAS-Cog-13 |
|---|---|---|---|---|
| Right supramarginal | −0.651*** | −0.753** | −0.233** | 0.285*** |
| Right GPe | −0.555** | −0.610* | −0.284*** | 0.281*** |
| Right precuneus | −0.476** | −0.637* | −0.235** | 0.262*** |
| Left precuneus | −0.441** | −0.589* | −0.166* | 0.228** |
| Right posterior cingulate | −0.467** | −0.483* | −0.188* | 0.192* |
| Right precentral | −0.461** | −0.699** | −0.194* | 0.180* |
| Right inferior parietal | −0.474** | −0.718** | −0.204* | 0.165* |

The diagnostic core comprises the seven regions whose parameters differed significantly in both the HC–MCI and HC–AD comparisons and correlated significantly with both MoCA and ADAS-Cog-13 scores. Group differences were evaluated using ANCOVA (HC, *n* = 161; MCI, *n* = 97; AD, *n* = 41) and are reported as ANCOVA-adjusted Cohen’s *d*, with negative values indicating higher parameter values in the impaired group. Associations with clinical scores are reported as partial Spearman correlations (MoCA, *n* = 255; ADAS-Cog-13, *n* = 254). All analyses were controlled for age and sex, and all *p*-values were Benjamini–Hochberg corrected across the 80 regions, separately for each comparison and assessment. Statistical significance is indicated by \* for *p* < 0.05, \*\* for *p* < 0.01, and \*\*\* for *p* < 0.001. Regions are ordered by descending ADAS-Cog-13 partial correlation. HC: healthy controls; MCI: mild cognitive impairment; AD: Alzheimer’s disease; MoCA: Montreal Cognitive Assessment; ADAS-Cog-13: Alzheimer’s Disease Assessment Scale-Cognitive subscale (13-item version); GPe: globus pallidus externus.

### Gradient-guided *in silico* perturbations restore healthy-like dynamics

Treating the fitted patient models as a computational testbed for intervention, we tested whether targeted changes in local dynamics can bring each AD patient’s simulated activity closer to that of healthy individuals. For each patient, the five regions to which the fit to a matched healthy control was most sensitive were displaced by a fixed step in the direction that decreases the loss, and the result was scored against a different matched control (see Methods).

Gradient-guided recovery significantly reduced the loss relative to baseline (*d* = 0.481, *p* = 1.39 *×*10^*−*3^; Fig. 3A), improving the fit to healthy targets in 61% of patients. On average, the loss decreased by 0.047 from a baseline of 0.637, closing almost 85% of the gap to the mean loss obtained when HC models were scored against their own matched HC controls (0.581). Gains were largest in patients whose baseline dynamics were furthest from healthy targets (*ρ* = 0.809, *p* = 1.62 *×* 10^*−*10^) and showed no significant association with the quality of the original fit (*ρ* =− 0.183, *p* = 0.251). To determine whether this effect depends on the choice of regions, we compared it with 500 random sets of five regions displaced in the same healthy-directed manner. Random sets improved the fit modestly on average (*d* = 0.152), so the gradient direction alone carries some information, but none matched gradient-guided selection (maximum *d* = 0.337; Fig. 3B).

**Figure 3.**
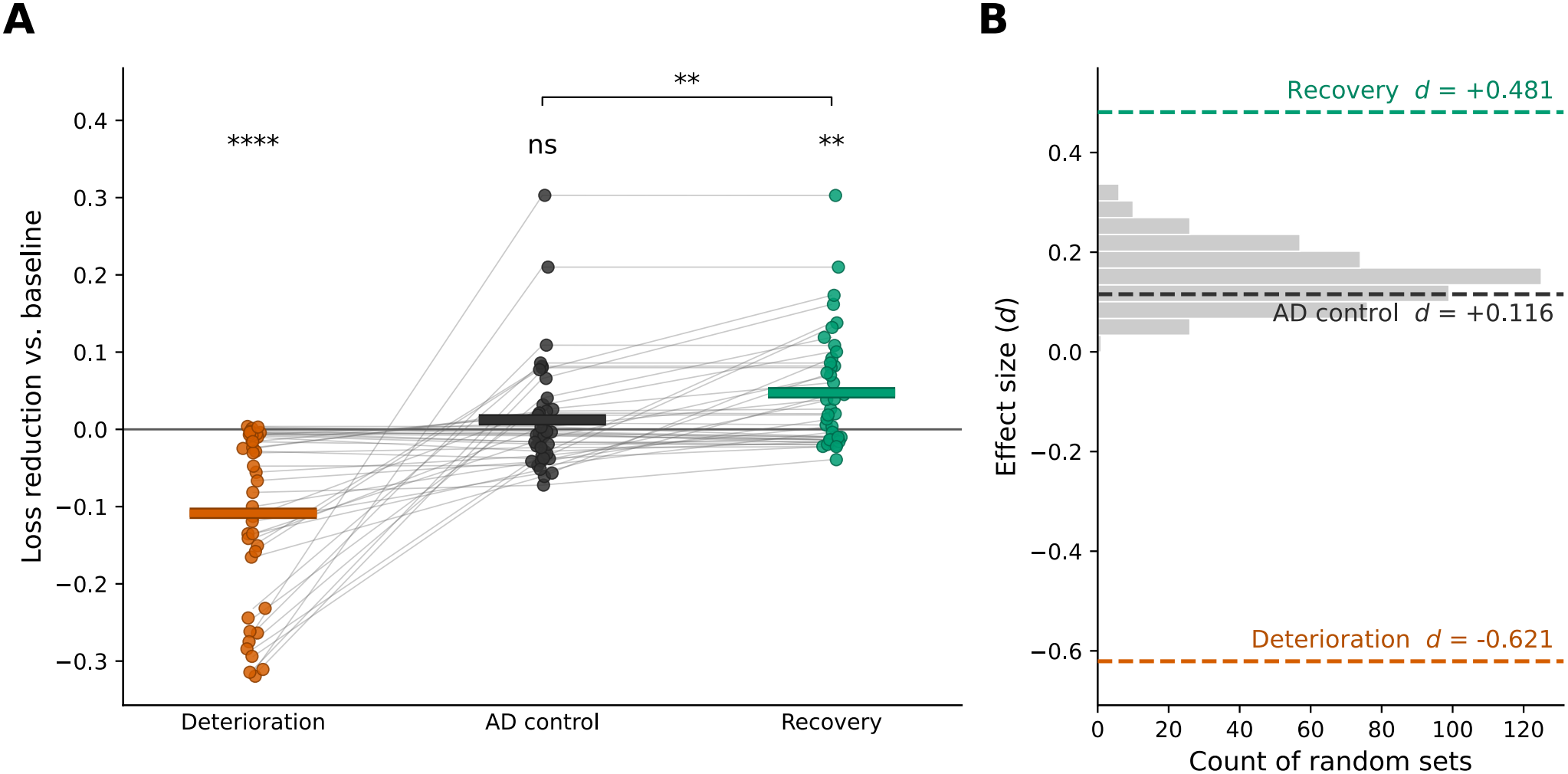
Gradient-guided *in silico* perturbations in AD patients. (A) Per-patient loss reduction relative to baseline (*n* = 41 patients) for gradient-guided deterioration, AD-directed control, and gradient-guided recovery; positive values indicate simulated dynamics closer to those of held-out healthy controls. Grey lines connect values from the same patient; horizontal bars indicate means. Symbols above each condition show paired Wilcoxon signed-rank tests against baseline, and the bracket shows the comparison between the AD-directed and recovery conditions: ** for *p <* 0.01, **** for *p <* 0.0001, and ns for not significant. (B) Distribution of effect sizes (paired Cohen’s *d* relative to baseline) across 500 random sets of five regions displaced in the healthy-directed manner. Dashed lines mark the effect sizes of the recovery, deterioration, and AD-directed conditions.

The effect was also strongly direction-dependent: displacing the same regions by the same magnitude in the opposite direction increased the loss by 0.109 (*d* =− 0.621, *p* = 2.27 *×*10^*−*11^), improving the fit in only 7% of patients. This deterioration was more than twice the magnitude of the recovery, suggesting that patient models are considerably easier to push away from healthy dynamics than toward them.

Finally, to test whether the improvement was specific to healthy targets, we applied steps derived from the gradient toward a matched AD patient instead. These AD-directed perturbations did not significantly improve the fit to healthy targets (*d* = 0.116, *p* = 0.969), falling within the random-set distribution, and were significantly outperformed by gradient-guided recovery (*d* = 0.438, *p* = 1.26 *×*10^*−*3^). The additional gain of recovery over AD-directed steps alone corresponds to nearly two-thirds of the gap to healthy controls. The healthy-specific content of the intervention therefore depends on both where and in which direction each model is perturbed.

### A recovery core that steers dynamics toward healthy states

We used two complementary criteria to find the regions that drive the effect of gradient-guided perturbations. First, across 500 random sets, the sets including a given region reduced the loss significantly more than the sets without it for 11 regions. Second, 6 regions were selected among each patient’s most sensitive regions significantly more often than expected by chance (6.25%). All six regions meeting the second criterion also met the first and were defined as the recovery core (Table 2). The recovery core shared no regions with the diagnostic core, indicating that the regions whose parameters best reflect the disease are not those through which a patient’s dynamics can be most effectively shifted toward healthy-like ones.

**Table 2.** Contributions of the recovery core regions to *in silico* recovery in the ADNI dataset.

| Region | Recovery contribution<br>(CLES %) | Patient consistency<br>(Selection rate %) |
|---|---|---|
| Right transverse temporal | 95.11**** | 89.76**** |
| Right pericalcarine | 80.07**** | 76.59**** |
| Left transverse temporal | 85.70**** | 71.71**** |
| Right pars orbitalis | 76.74**** | 63.90**** |
| Left pars orbitalis | 71.50** | 46.83**** |
| Right cuneus | 66.04* | 33.66** |

The recovery core comprises the six regions that contributed significantly to recovery across random perturbation sets and were selected significantly above chance across patients. Recovery contributions were evaluated across 500 random sets of five regions using one-sided Mann–Whitney *U* tests and are reported as the CLES, i.e., the percentage of comparisons in which a set containing a given region reduced the loss more than a set without it (chance level: 50%). Selection rates are the mean, across patients (*n* = 41), of the percentage of matched controls for which the region was among the five regions with the largest absolute healthy-directed gradients (chance level: 6.25%), evaluated using one-sided one-sample Wilcoxon signed-rank tests. All *p*-values were Benjamini–Hochberg corrected across the 80 regions. Statistical significance is indicated by \* for *p* < 0.05, \*\* for *p* < 0.01, \*\*\* for *p* < 0.001, and \*\*\*\* for *p* < 0.0001. Regions are ordered by descending selection rate. CLES: common-language effect size.

### Diagnosis and recovery scale oppositely with structural connectivity

We then asked which network properties make a region diagnostic or recovery-relevant. Using rank-based regression tested against spatially autocorrelated nulls (Table 3), we modeled regional diagnostic and recovery scores as a function of structural strength, parameter variability, and distance to bifurcation. Structural strength was the only predictor of diagnostic scores that survived spatial correction, with a positive association that held both directly (*ρ* = 0.479, *p*_MSR_ = 1.00 *×* 10^*−*3^) and after controlling for parameter variability 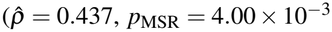 Fig. 4A). This association was preserved when restricted to cortical regions 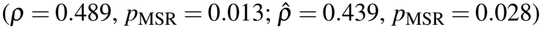; disease-related alterations thus concentrate in structural hubs.

**Table 3.** Rank-based multiple linear regression models predicting regional diagnostic and recovery scores.

| Predictor | Diagnostic score (*R*<sup>2</sup><sub>adj</sub> = 0.279) |  | Recovery score (*R*<sup>2</sup><sub>adj</sub> = 0.858) |  |
|  | *β* | *p*<sub>MSR</sub> | *β* | *p*<sub>MSR</sub> |
|---|---|---|---|---|
| Structural strength *C*<sub>str</sub> | 0.412 | 0.013 | −0.430 | 3.00 × 10<sup>−4</sup> |
| Parameter variability *V*<sub>HC</sub> | −0.304 | 0.053 | −0.864 | 3.00 × 10<sup>−4</sup> |
| Distance to bifurcation *B*<sub>AD</sub> | 0.049 | 0.742 | −0.114 | 0.121 |

Diagnostic scores are the absolute ANCOVA-adjusted effect sizes of the HC–AD comparison; recovery scores are the absolute values of the healthy-directed gradients averaged across matched controls and patients. Structural strength is the total structural connectivity of each region, parameter variability is the standard deviation of its bifurcation parameter across HC subjects, and distance to bifurcation is the mean absolute value of its bifurcation parameter across AD patients. All scores and predictors were rank-transformed and z-scored across the 80 regions before model fitting. Spatial *p*-values (*p*<sub>MSR</sub>) were derived from 5,000 Moran spectral randomization surrogates and Benjamini–Hochberg corrected across the three predictors of each model. Multicollinearity was low in both models (all VIF < 1.4). *β*: standardized regression coefficient; *R*<sup>2</sup><sub>adj</sub>: adjusted coefficient of determination; HC: healthy controls; AD: Alzheimer’s disease; MSR: Moran spectral randomization; VIF: variance inflation factor.

**Figure 4.**
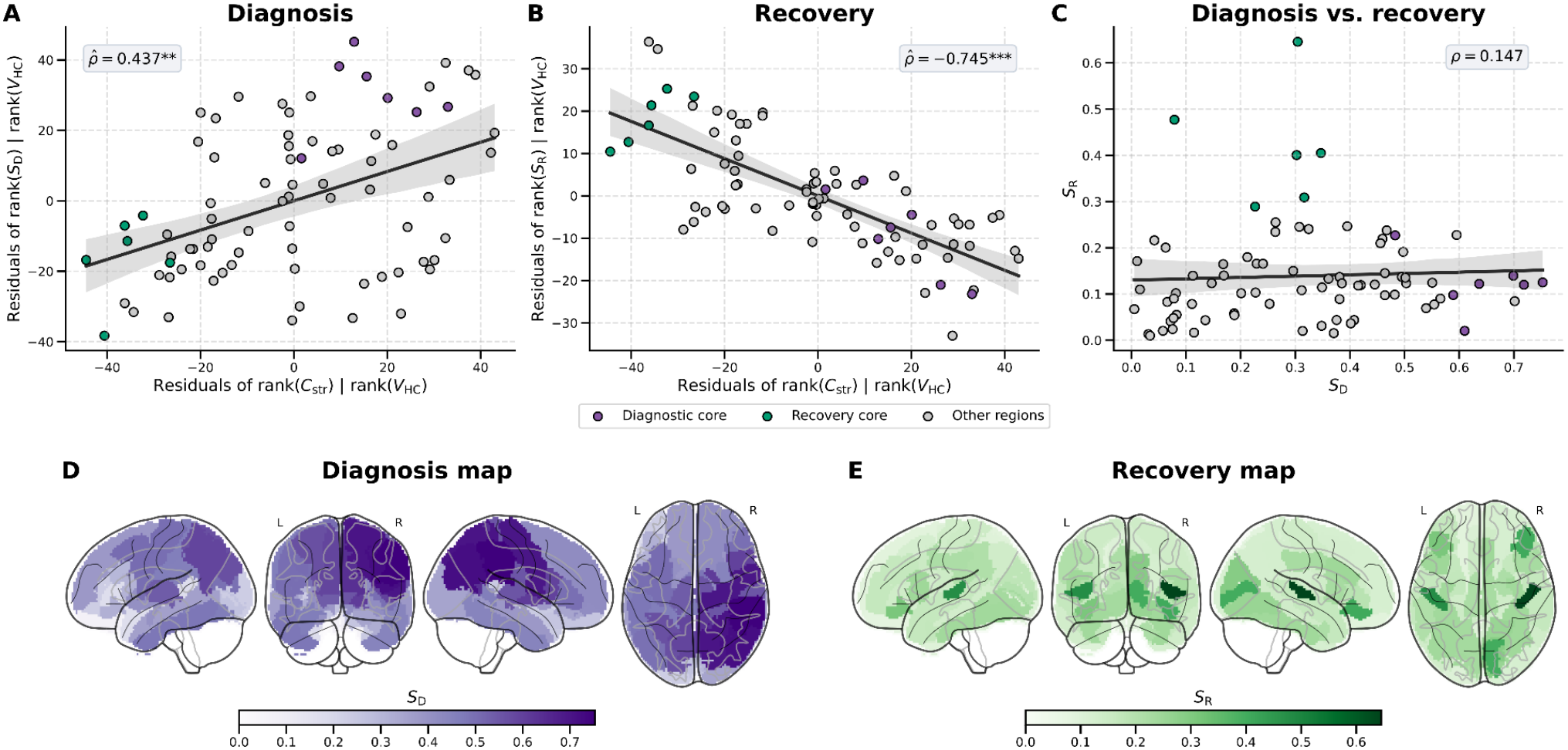
Topological dissociation between diagnosis and recovery. (A, B) Partial associations between structural strength and the diagnostic (A) and recovery (B) scores, controlling for parameter variability; axes show residuals of rank-transformed values after regressing out the rank of *V*_HC_, and 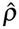 denotes the partial Spearman correlation. (C) Relationship between diagnostic and recovery scores (Spearman *ρ*). In A–C, each point represents one region (*n* = 80), and regions of the diagnostic and recovery cores are highlighted. Lines with shaded bands indicate linear fits with 95% confidence intervals. Significance was assessed against 5,000 Moran spectral randomization nulls: * for *p <* 0.05, ** for *p <* 0.01, *** for *p <* 0.001. (D, E) Cortical maps (*n* = 62 regions) of the diagnostic (D) and recovery (E) scores in left lateral, posterior, right lateral, and dorsal views; darker colors indicate higher scores. Subcortical regions are not displayed.

Recovery scores showed the opposite profile, with both structural strength and parameter variability acting as negative predictors (Table 3). The direct association with structural strength was weak and not significant against spatial nulls 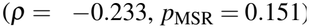, but became strong once parameter variability was controlled for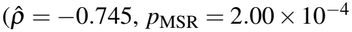; Fig. 4B). This masking was driven by subcortical regions, which combined low recovery scores with high parameter variability across the full range of structural strength (Supplementary Fig. 5). Restricted to cortical regions, the direct association was significant (*ρ* =− 0.457, *p*_MSR_ = 3.00 *×*10^*−*3^) and strengthened further after controlling for parameter variability 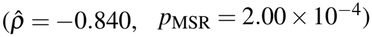, indicating that weakly connected cortical regions offer the greatest leverage for recovery.

Diagnostic and recovery scores were not significantly correlated with each other (*ρ* = 0.147, *p*_MSR_ = 0.449; Fig. 4C), and were virtually uncorrelated within the cortex (*ρ* = 0.026, *p*_MSR_ = 0.840), consistent with their opposite dependence on structural strength. Spatially, both scores were predominantly right-lateralized (six of seven diagnostic and four of six recovery regions), with recovery scores being more focally distributed than diagnostic scores (Fig. 4D, E). Recovery scores computed from AD-directed gradients were nearly identical to those computed from healthy-directed gradients (*ρ* = 0.991, *p*_MSR_ = 2.00 *×* 10^*−*4^). Weakly connected regions are thus the network’s points of leverage whatever the target, and what makes an intervention healthy-specific is its direction and choice of regions.

## Discussion

Computational neuroscience has often treated individual variability in a Platonic way, regarding it as noise to be regressed out on the way to an ideal representative concept. Yet this drive toward abstraction risks repeating the very fallacy Nietzsche diagnosed in the construction of human knowledge:

> *Every concept arises from the equation of unequal things. Just as it is certain that one leaf is never totally the same as another, so it is certain that the concept “leaf” is formed by arbitrarily discarding these individual differences and by forgetting the distinguishing aspects [*…*] We obtain the concept, as we do the form, by overlooking what is individual and actual; whereas nature is acquainted with no forms and no concepts*^*35*^.

Whole-brain modeling has largely followed this path, through uniform regional dynamics, group-level models, and group-averaged targets. In this work, we took the opposite route: we fit every region of every individual and compared each Alzheimer patient’s perturbations against individual healthy controls. Doing so improved the fit to both static and dynamic connectivity, including on held-out data, and turned each patient’s model into a guide to where, and in which direction, its dynamics should change to approach those of healthy individuals.

Our central finding is a dissociation between diagnosis and recovery: in our models, the regions where Alzheimer’s disease is most visible are not those through which it can best be counteracted. Disease-related parameter changes concentrate in a diagnostic core of structural hubs that tracks cognitive decline, whereas gradient-guided perturbations draw their leverage from a recovery core of weakly connected cortical regions, with no region in common. Leverage in the periphery appears to be largely a property of the network itself, independent of the target; what makes the intervention healthy-specific is the direction of each patient’s perturbation and the selection of regions.

Methodologically, these results rest on fitting both static and dynamic connectivity, region by region and subject by subject, at a computational cost that keeps large cohorts within reach: all our analyses can be reproduced on a single commercial GPU. The four-step ablation on the HCP resting-state data showed that regional heterogeneity and individualization mainly improved the fit to static and dynamic connectivity, respectively, and that their combination closed over 90% of the gap between a homogeneous group-level baseline and the within-subject benchmark. Although individual fits partly adapted to segment-specific fluctuations, this combination remained the best-performing approach on held-out data, where it still closed 63% of the gap. The fitted parameters also carried information about cognitive state: in an eight-way classification of resting and task conditions, the 80 regional parameters achieved over 80% of the accuracy obtained with the full 3,160-edge functional connectivity despite a nearly 40-fold compression, and exceeded our previous accuracy benchmark on the same task battery (76.55% vs. 62.63%)^36^. Other recent efforts have also moved toward high-dimensional whole-brain models, using different strategies to make the fitting tractable. Zhang and colleagues^20^ relied on proxy features and heuristic gradient adjustments validated on synthetic data, and Wischnewski and colleagues^29^ fitted around 100 parameters to static connectivity with derivative-free optimization on supercomputing clusters. Our ablation complements these approaches by quantifying on empirical data what each modeling choice is worth, and by making dynamic connectivity directly accessible to gradient-based fitting. Most closely related is the concurrent work of Pille and colleagues^32^, whose open-source library brings gradient-based fitting to a broad range of whole-brain models and which independently adopted a closely related loss for dynamic connectivity; our work carries this approach to individual subjects and to disease.

Gradient-guided perturbations shifted patient models toward held-out healthy individuals on average, closing almost 85% of the gap to the fit that healthy models achieve against other healthy individuals, and the accompanying controls clarify what this improvement depends on. It depended on where the model was perturbed, as no random set of regions matched it even when displaced in the same healthy-directed manner. It also depended on the direction of the perturbation, as reversing it worsened the fit rather than improving it, with deterioration effects far exceeding the recovery ones for steps of the same size. Each patient model thus behaves like a system displaced onto a steep, asymmetric flank of its dynamical landscape, where further displacement is disproportionately costly and recovery correspondingly modest. Part of this asymmetry is expected for any fixed-size step on a curved loss landscape, so whether it also reflects the disease, as when disease-related changes become self-reinforcing^37^, remains to be tested. In practical terms, the asymmetry implies that any intervention will need to manage a comparatively narrow margin between benefit and harm, in which the direction of the intervention matters as much as its location. The improvement was also specific to healthy targets: steps toward other patients did not reproduce it, and the gain beyond such steps accounted for nearly two-thirds of the discussed gap. Because gradients identify candidate regions for each patient directly, the search requires no exhaustive simulation of candidate sites, and scoring against held-out individuals guards against improvements that merely move a model toward a group average.

The concentration of disease-related alterations in structural hubs is consistent with the hub-vulnerability hypothesis: the sustained activity and long-range wiring of hubs make them inherently vulnerable to diverse pathogenic factors, and their topological centrality means that damage to them disrupts global communication more than damage elsewhere^10,11,37^. Conversely, the leverage of weakly connected regions matches a principle from network control theory: modal controllability, which quantifies how efficiently a node can drive a network into difficult-to-reach states, is highest at weakly connected nodes^38^. Whereas Gu and colleagues derived this principle analytically from linear dynamics on the structural connectome, our result arrives at the same conclusion through nonlinear, individually fitted dynamics constrained by empirical fMRI, and for a disease-relevant transition. Within the model, one plausible contributor is the coupling itself. The dynamics of strongly connected regions are dominated by input from the rest of the network, which may buffer changes in their local parameters, in line with leverage being largely independent of the target. A concurrent study using a different model class, reservoir computing without a structural connectome, likewise found in ADNI data that the most effective stimulation sites were not those where patients’ models deviated most from controls^39^. Together, these findings point to a duality in network architecture: highly connected hubs bear the brunt of degeneration and are the most sensitive markers of decline, whereas weakly connected regions, less constrained by the rest of the network, offer the greatest leverage for shifting its dynamics.

In current rTMS protocols for AD, target regions are chosen largely for anatomical accessibility and known relevance to memory: the dorsolateral prefrontal cortex for executive and working-memory function^7,40^, the precuneus for episodic memory^8,9^, and cortical sites from which the hippocampal memory network can be reached indirectly^41,42^. In our models, the precuneus belonged to the diagnostic core. The strongest recovery effects came instead from weakly connected regions, which may deserve attention as complementary candidates. Although none of them is a primary target of current AD protocols, several have appeared in the stimulation literature in other contexts. The antidepressant effect of prefrontal rTMS in late-life depression, often comorbid with AD, scaled with the electric field reaching the pars orbitalis^43^. The transverse temporal gyrus, the strongest region on both recovery criteria, hosts the primary auditory cortex, which has long been a proof-of-concept region for stimulation-induced cortical plasticity: it was among the first cortical areas shown capable of both LTP- and LTD-like changes under repetitive magnetic stimulation in early animal studies^44^. The occipital cortex, which contains the pericalcarine and cuneus regions, has recently been proposed as an additional target in a multifocal transcranial pulse stimulation protocol aimed at enhancing visuoconstructive function^45^. However, because the transverse temporal gyrus lies within the Sylvian fissure and pericalcarine cortex along the calcarine sulcus, these regions may be better suited to techniques with deeper focal reach than to conventional rTMS. More broadly, our perturbations acted on five regions at once, in line with multi-site protocols such as rTMS-COG^46^ and multifocal TPS^45^.

Several limitations qualify how far these results should be taken, most of which trace back to the same fact: this is a computational proof-of-concept, evaluated on cross-sectional data, rather than a validated clinical instrument. Some of them concern the data and how they were represented. Because both datasets are cross-sectional, we cannot yet ask whether an individual’s parameters predict their subsequent decline, nor whether a real intervention at one of our candidate targets would reproduce the model’s *in silico* prediction; only longitudinal and interventional data can answer either question. The AD group is comparatively small (*n* = 41), and diagnoses were syndromic rather than confirmed by molecular biomarkers (e.g., amyloid-*β* or tau PET), so our findings concern the clinical AD spectrum rather than its underlying pathology. Finally, each brain was represented with a single parcellation and a structural connectome group-averaged from healthy subjects; while individual connectomes add little subject-specific information about functional connectivity^47^, regional parameters might partially absorb unmodeled neurodegeneration, such as white-matter degeneration or regional volume loss, which could contribute to the diagnostic signal at hubs. Two further limitations concern the perturbation framework itself. *In silico* parameter perturbation is an idealization: displacing a region’s bifurcation parameter does not model any specific deliverable stimulation waveform, dose, or duration, so the regions identified here should be read as candidate targets, not candidate protocols. In addition, gradients describe the sensitivity of the fit to small changes, and larger interventions could behave differently. These caveats mark how far a computational demonstration still is from an actionable clinical tool, and bringing those two worlds closer together should be the focus of future work.

All models simplify, and a supercritical Hopf oscillator coupled through a tractography-derived connectome is a considerable simplification of what any single cortical or subcortical region actually does. George Box’s often-quoted observation that “all models are wrong, but some are useful”^48^ is a fair description of the trade-off we made throughout this work: in exchange for abstracting each region’s dynamics down to a single bifurcation parameter, we obtain a model that is fully generative, individually fittable at scale, and open to the kind of counterfactual, *in silico* perturbation that purely descriptive connectivity measures cannot support. Our results suggest that this trade-off is a productive one for Alzheimer’s disease research specifically, and plausibly for computational neuroscience more broadly.

## Methods

### Data and model overview

Neuroimaging data from two independent, publicly available repositories were analyzed. The first dataset comprised 970 young adults from the Human Connectome Project (HCP; March 2017 release), each scanned during a resting-state session and seven task-based sessions (working memory, motor, gambling, language, social cognition, emotion, and relational reasoning). The second dataset comprised resting-state data from the third phase of the Alzheimer’s Disease Neuroimaging Initiative (ADNI), including 161 healthy controls (HC), 97 patients with mild cognitive impairment (MCI), and 41 patients with Alzheimer’s disease (AD). All participants gave written informed consent, and the original studies were approved by the Washington University Institutional Review Board (HCP) and the institutional review boards of all participating ADNI sites. For both datasets, regional BOLD time series were extracted using the 80-region DK80 parcellation^49^.

From these time series, two empirical observables were computed: static functional connectivity (FC), the matrix of pairwise Pearson correlations between regional BOLD signals, and phase functional connectivity dynamics (FCD), which captures the temporal recurrence of whole-brain phase-coherence patterns^50^. ADNI observables were harmonized across acquisition sites using ComBat^51,52^ (Supplementary Fig. 6). These observables were reproduced with a whole-brain network model in which each of the *N* = 80 regions follows the normal form of a supercritical Hopf bifurcation^12^. Regions are coupled through a group-averaged structural connectome *C*_*i j*_ from healthy subjects, scaled by a global coupling factor *G*. Each region oscillates at an intrinsic frequency *ω*_*j*_, set to the group-averaged peak frequency of its narrowband empirical BOLD signal, and its bifurcation parameter *a* _*j*_ determines whether it operates in a noise-driven (*a* _*j*_ *<* 0) or oscillatory (*a* _*j*_ *>* 0) regime. Full details on participants, image acquisition, parcellation, preprocessing, clinical assessments, functional connectivity measures, harmonization, and the brain network model are provided in the Supplementary Information.

### Loss function for model fitting

FC fit is commonly assessed with the Pearson correlation coefficient^12,13,16,53,54^ and FCD fit with the Kolmogorov–Smirnov (KS) distance between two cumulative distribution functions *F*(*x*) and *G*(*x*)^12,13,17,18^:

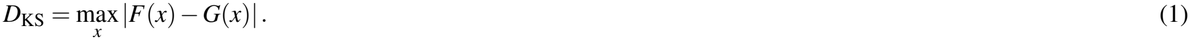

Because *D*_KS_ depends only on the single point of maximal deviation, it changes only in discrete jumps as the model parameters vary and remains constant in between. Its gradient is either undefined or zero, so it does not provide a useful signal for gradient-based optimization. In this work, it was replaced with the Wasserstein distance from optimal transport theory^33^, which integrates the absolute difference between the two cumulative distribution functions over all values:

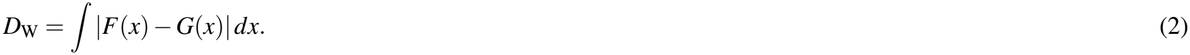

Unlike *D*_KS_, *D*_W_ captures differences in the location, spread, and shape of the distributions, providing informative gradients. This conceptual relationship is illustrated in Supplementary Fig. 7. In practice, *D*_W_ was computed in its quantile form, as the mean absolute difference between sorted FCD values (linearly interpolating the smaller sample). A closely related loss based on cumulative distribution functions was concurrently adopted by Pille and colleagues^32^.

Previous research indicates that FCD is a more restrictive observable than FC when calibrating the Hopf model^12^. However, the regions in the parameter space that optimize FCD do not overlap with those that optimize FC^55^. Therefore, a composite loss function combining both observables was defined as follows:

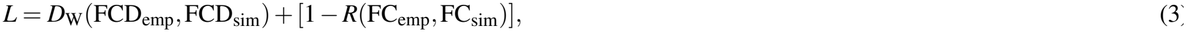

where *R* denotes the Pearson correlation coefficient, and a loss value of 0 indicates a theoretically perfect fit. By combining both terms, the optimization process is constrained to make the simulated BOLD signals simultaneously reflect the static and temporal connectivity features of the empirical data. The two terms were weighted equally to avoid introducing an arbitrary hyperparameter. Fig. 5 shows the loss over a grid of *G* and a uniform bifurcation parameter *A*: optimizing either term alone degrades the fit to the other observable, while the composite loss has a narrower optimum that balances both.

**Figure 5.**
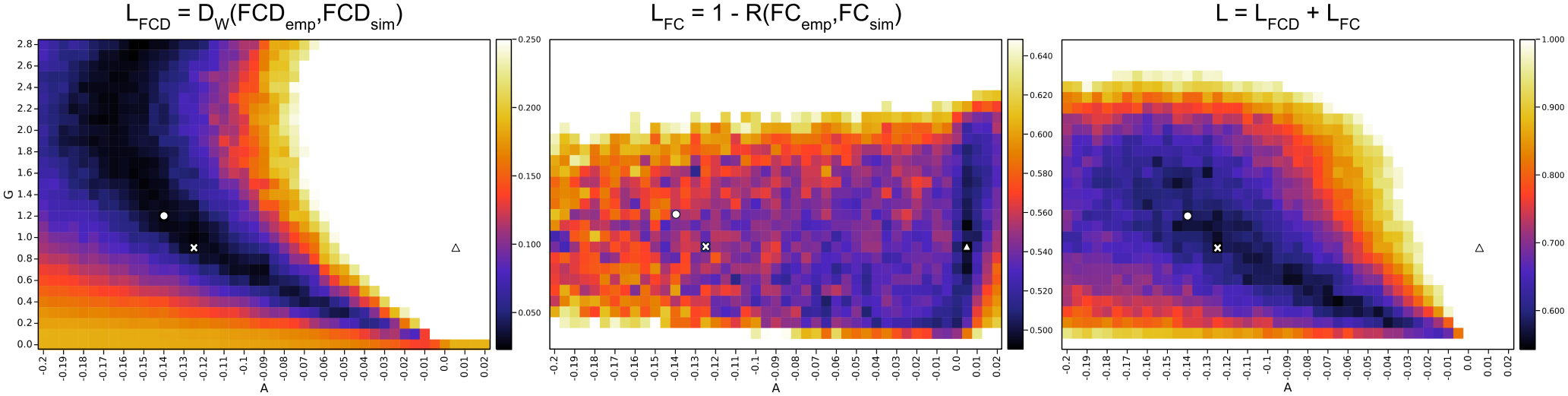
Visual decomposition of the dual-observable loss function used for model optimization. Loss landscapes over a grid of the global coupling factor (*G*) and a homogeneous bifurcation parameter (*A*) for the FCD term (left), the FC term (middle), and the composite loss (right). Darker shading indicates lower loss, that is, a better fit. White circles, triangles, and crosses mark the optimum of the FCD term, the FC term, and the composite loss, respectively.

### Optimization strategies

Four optimization strategies of increasing complexity were compared, crossing model type (homogeneous vs. heterogeneous) with fitting level (group vs. individual): strategy 1, homogeneous/group; strategy 2, homogeneous/individual; strategy 3, heterogeneous/group; and strategy 4, heterogeneous/individual. Homogeneous models had two free parameters, *G* and a uniform bifurcation parameter (*a* _*j*_ = *A* for all regions), whereas heterogeneous models optimized *G* together with all 80 regional bifurcation parameters. Group-level fitting derived a single parameter set matching a group’s averaged empirical data, while individual-level fitting derived one set per subject. For direct comparison of model performance across all four strategies, the simulated observables generated from the group-level parameters were scored against the empirical data of each subject individually. Stepwise improvements in individual-level loss distributions between consecutive strategies were tested with paired Wilcoxon signed-rank tests, with paired Cohen’s *d* as the effect size. Across all subjects and optimization configurations, the structural connectivity matrix *C*_*i j*_ and intrinsic frequencies *ω*_*j*_ were held constant at their group-averaged baseline values. Generalization and reproducibility were evaluated using the 400 resting-state volumes preceding the analyzed HCP segment, which were not used for model fitting. As an empirical benchmark of within-subject reproducibility, the composite loss was computed between the FC and FCD of the two segments. To assess out-of-sample generalization, the parameters of all four strategies were additionally scored against the held-out segment, and strategies 3 and 4 were compared using the same paired tests.

For the homogeneous models (strategies 1 and 2), *G* and *A* were identified via grid search. The defined search space was *A∈* [*−*0.2, 0.02], step 0.005; *G ∈* [0, 2.8], step 0.1.

Because navigating an 81-dimensional parameter space via grid search is computationally intractable, the heterogeneous models (strategies 3 and 4) were fitted using gradient-based optimization. This procedure was implemented using a custom PyTorch training loop governed by the Adam optimizer and the OneCycle learning rate scheduler. Optimization was conducted over 100 iterations with a maximum learning rate of 0.05 for strategy 3 and of 0.01 for strategy 4, with individual-level fits processed in batches of 12 subjects. For convergence stability, the fits were initialized sequentially: strategy 3 from the optimum of strategy 1, and every strategy 4 fit (regardless of the subject, task, or diagnosis) from the group-level control parameters of strategy 3 (i.e., the resting-state parameters for the HCP dataset and the healthy control parameters for the ADNI dataset).

Convergence in the HCP dataset was monitored by tracking, per group, the mean trajectories of the composite loss and of the regional parameter updates on a representative batch of 12 subjects. For each step *t*, the squared parameter update norm was computed as:

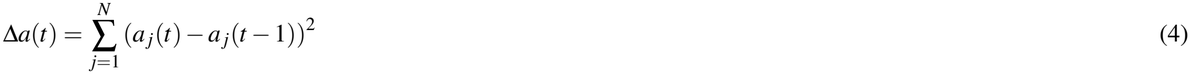

and averaged across subjects.

### Simulation pipeline

Numerical integration of the coupled differential equations governing the whole-brain network model was performed using the stochastic Euler–Maruyama method, with integration steps chosen as integer divisors of the respective dataset TRs (0.09 s for HCP and 0.1 s for ADNI), and the standard deviation of the additive noise set to 0.01. To remove the influence of initialization transients, each run was simulated for the length of the empirical recording plus 80 additional volumes (TRs), which were discarded. The simulated time series were then subsampled to match the specific TR of the respective dataset and then band-pass filtered using the same procedure applied to the empirical data (see “Neuroimaging acquisition” and “BOLD time series extraction” in the Supplementary Information).

Because the model is stochastic, each parameter configuration was simulated across an ensemble of 20 independent runs, and observables were then combined into a single representative observable: FC matrices were aggregated by applying a Fisher z-transformation, averaging the z-scores across all runs, and reverting to correlation coefficients via the inverse transform, while FCD values were concatenated across all runs into a single cumulative distribution. Robustness to stochastic noise was tested by running strategy 4 twice on 12 HCP subjects with different random seeds and comparing the resulting 960 regional parameter estimates using Pearson correlation and RMSE (on subject-specific deviations from the batch mean) and Bland–Altman analysis (on raw estimates).

### Individual-level classification

A multi-class predictive analysis was performed on the HCP data to quantify the discriminative power of the model parameters for individual subjects. The input for this classification task consisted of an 80-element array per participant and group, integrating all regional bifurcation parameters. Features were scaled with a robust scaler (median and interquartile range), and classification was performed with a linear Support Vector Machine (SVM). Data were partitioned with subject-wise stratified 5-fold splitting, which balances the eight groups across partitions while keeping all sessions of a given subject within the same partition. One partition (20% of subjects) was held out as an independent test set, and the remaining data were evaluated with 5-fold cross-validation using the same scheme, followed by a final assessment on the test set. Statistical significance was established by generating a permutation null distribution through randomly shuffling the group labels across subjects (200 permutations) and recalculating the 5-fold cross-validation accuracy. As a benchmark, the same linear SVM classifier was trained on the 3,160 upper-triangular edge weights of each participant’s empirical FC matrix.

### Group comparisons and clinical correlations

Differences in the regional bifurcation parameters across the HC, MCI, and AD groups were evaluated with an analysis of covariance (ANCOVA): for each of the 80 regions, a linear model was fitted with diagnostic group as the main factor and age and sex as covariates. Pairwise covariate-adjusted differences (HC–MCI, HC–AD, and MCI–AD) were then extracted, and their magnitude was quantified using an ANCOVA-derived effect size, computed as

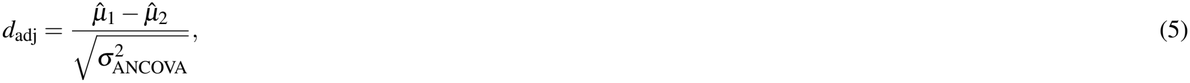

where 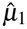 and 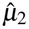 are the covariate-adjusted means of the two groups being compared, and 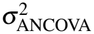 is the residual variance from the ANCOVA model.

Additionally, to determine whether model parameters capture the severity of cognitive decline, their statistical association with two global clinical assessments (MoCA and ADAS-Cog-13) was evaluated using partial Spearman rank correlations (*ρ*), controlling for age and sex across all participants. The Benjamini–Hochberg correction was applied to the *p*-values of the ANCOVA (separately for each pairwise comparison) and partial correlation analyses (separately for each assessment). Regions significant in all four analyses (FDR-corrected *p <* 0.05) were defined as the diagnostic core.

### *In silico* perturbation procedures

A whole-brain perturbation framework was designed to identify, for each AD patient, which changes in regional dynamics bring the simulated activity closer to that of healthy individuals. The individually fitted parameters obtained with optimization strategy 4 served as the unperturbed baseline. Perturbations were defined at the single-subject level and evaluated against the empirical data of individual healthy controls rather than against a group-averaged target.

Each of the 41 AD patients was first paired with *n*_*m*_ = 5 HC subjects. Candidate controls were restricted to subjects of the same sex and ranked by absolute age difference, with ties broken by the absolute difference in years of education. The same procedure was applied within the AD group, excluding the patient themselves, to obtain five matched AD patients per patient. The empirical FC and FCD of the matched subjects served as the targets of the perturbation analysis.

For each AD patient *s* and each matched subject *m*, the regional sensitivity of the model fit was quantified by the gradient of the composite loss with respect to the bifurcation parameter of each region *j*:

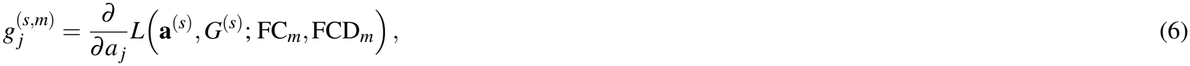

where **a**^(*s*)^ and *G*^(*s*)^ are the fitted parameters of patient *s*, and FC_*m*_ and FCD_*m*_ are the empirical observables of the matched subject *m*. Gradients were obtained by backpropagation through the same simulation pipeline used during model fitting. This procedure was carried out for each of the five matched controls, producing healthy-directed gradients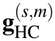, and for each of the five matched patients, producing AD-directed gradients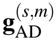.

Given a gradient vector **g**, the perturbation set *S* was defined as the *k* = 5 regions with the largest absolute gradients, i.e., the regions to which the fit was locally most sensitive. Each selected region was displaced by a fixed step of magnitude *ε* = 0.03 (comparable to the median absolute difference between AD and HC group-mean parameters across regions, 0.028) in the direction that locally decreases the loss, while all remaining parameters were kept at their fitted values:

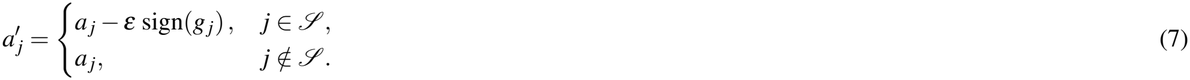

This single fixed-size signed-gradient step gave every selected region a displacement of identical size, so that perturbation conditions differed only in which regions were perturbed and in which direction.

To prevent the same data from being used both to choose a perturbation and to score it, regions and directions came from a matched subject *m* while their scoring was against the empirical FC and FCD of a different matched control *t* ≠ *m*. All *n*_*m*_(*n*_*m*_*−* 1) = 20 ordered pairs (*m, t*) were scored, and the resulting losses were averaged to obtain a single value per patient and condition:

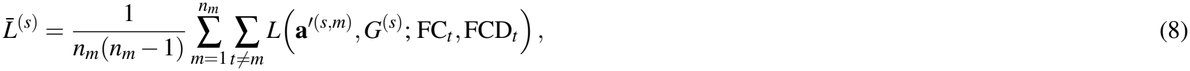

where **a**^*′*(*s,m*)^ is the perturbed parameter vector derived from matched subject *m*. Five conditions were compared within this scheme, all scored against the same held-out healthy targets:

- **Baseline:** the patient’s fitted, unperturbed parameters, providing the reference loss.
- **Gradient-guided recovery:** regions and directions derived from the healthy-directed gradient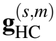, applied as in Eq. (7).
- **Gradient-guided deterioration:** the same regions as in the recovery condition, displaced by the same magnitude in the opposite direction (*a*^*′*^_*j*_ = *a* _*j*_ + *ε* sign(*g*_*j*_)), to verify that the effect of the perturbation depends on its direction.
- **AD-directed control:** regions and directions derived from the AD-directed gradient 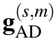, i.e., the step that moves the patient’s model toward another demographically matched AD patient. It tests whether improvements in the fit to healthy targets are specific to the healthy direction or arise from any data-informed displacement of the parameters.
- **Random-region null:** 500 sets of *k* = 5 regions drawn uniformly at random without replacement from the *N* = 80 regions. Each set was applied to all patients, with the direction at each region given by the sign of the healthy-directed gradient. This null retains the gradient-informed direction while removing the gradient-based region selection, thereby isolating the contribution of choosing which regions to perturb.

For the AD-directed control, the same 20 index pairs (*m, t*) were used, with *m* indexing the matched AD patients. The random number generator was reset to a fixed seed before each condition was simulated.

For each condition, the patient-wise loss reduction was defined as 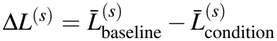, so that positive values indicate simulated dynamics closer to those of healthy individuals. Baseline losses were compared with those of the recovery, deterioration, and AD-directed conditions, and the AD-directed control was compared with the recovery condition, using paired Wilcoxon signed-rank tests and paired Cohen’s *d* effect sizes across patients. Associations of the loss reduction with baseline losses and original fitting losses were assessed using Spearman correlations across patients. For the random-region null, effect sizes relative to baseline were computed separately for each of the 500 sets, giving the null distribution against which the recovery effect was compared. As a reference for the loss attainable by healthy dynamics, the fitted models of HC subjects were scored against five HC subjects matched by the same procedure (excluding themselves).

### Regional contribution and selection analyses

Two regional criteria identified the regions through which gradient-guided perturbations drive recovery, one based on the simulated perturbation outcomes and one on the gradients.

The first criterion used the outcomes of the random-region null to test whether perturbing a region improved the fit to healthy targets. For each random set, the loss reduction relative to baseline was averaged across all AD patients. For each region, the loss reductions of sets containing it were compared with those of the remaining sets using one-sided Mann–Whitney *U* tests, so that a significant result indicates that perturbing the region in the healthy direction yields greater recovery than perturbing a typical region. Effect sizes are given as the common-language effect size (CLES), i.e., the probability that a randomly chosen set containing the region reduces the loss more than a randomly chosen set without it.

The second criterion tested whether a region was consistently selected as a perturbation target across patients. For each patient, its selection rate was defined as the fraction of the *n*_*m*_ matched controls for which the region belonged to the healthy-directed perturbation set *S*, i.e., was among the *k* regions with the largest absolute healthy-directed gradients. Selection rates were compared against the chance level of *k/N* = 0.0625 across patients using one-sided one-sample Wilcoxon signed-rank tests.

The Benjamini–Hochberg correction was applied to the *p*-values of both analyses. Regions significant in both analyses (FDR-corrected *p <* 0.05) were defined as the recovery core.

### Topological determinants of diagnostic and recovery scores

To compare the network properties underlying diagnosis and recovery, a regional score was defined for each. The diagnostic score *S*_D_ was defined as the absolute ANCOVA-adjusted effect size of the HC–AD contrast, quantifying how strongly each region separates the two groups. Because gradient-guided perturbations were shown to drive recovery (see Results), the recovery score *S*_R_ was defined as the absolute value of the healthy-directed gradients averaged across matched controls and patients, which measures how much the fit to healthy targets depends on each region.

Three regional features were considered as candidate predictors of both scores. Structural strength, *C*_str, *j*_ = ∑_*i*_ *C*_*i j*_, is the total structural connectivity of each region. Parameter variability, *V*_HC, *j*_, defined as the standard deviation of *a* _*j*_ across HC subjects, serves as a proxy for parameter identifiability, since a shallow loss landscape leaves a region’s parameter less constrained and its gradients smaller. Distance to bifurcation, *B*_AD, *j*_, was defined as the mean of | *a* _*j*_ | across AD patients.

The relationship between each score and these features was modeled using rank-based multiple linear regression. Scores and features were rank-transformed and z-scored, and the model

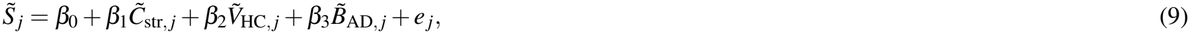

where the tilde denotes z-scored ranks, was fitted by ordinary least squares, separately for *S*_D_ and *S*_R_. Multicollinearity among predictors was evaluated using variance inflation factors (VIFs).

To account for spatial autocorrelation, 5,000 spatial null surrogates of each score were generated using Moran spectral randomization^56^, with spatial weights derived from the inverse inter-regional volumetric distances between DK80 parcel centroids. With 5,000 surrogates, the smallest attainable spatial *p*-value is 1*/*5,001 *≈* 2.00 *×*10^*−*4^. Each surrogate was rank-transformed and z-scored, and the model was refitted; spatial *p*-values (*p*_MSR_) were computed as the proportion of surrogates whose absolute *t*-statistic equalled or exceeded the empirical one, with the empirical value counted among the surrogates. The Benjamini–Hochberg correction was applied across the three predictors of each model.

The association between each score and structural strength was further characterized using zero-order Spearman correlations and partial Spearman correlations controlling for *V*_HC_, and the correspondence between the two scores was quantified using the Spearman correlation between *S*_D_ and *S*_R_. To test how the recovery score depends on the target of the perturbation, an analogous score was computed from the AD-directed gradients and correlated with *S*_R_. As a sensitivity analysis, correlations were recomputed using cortical regions only, with spatial nulls regenerated from the corresponding cortical weight matrix. For all correlations, spatial *p*-values were obtained analogously from Moran spectral randomization surrogates.

### Statistics and reproducibility

Statistical tests, sample sizes, and multiple-comparison corrections are described in the corresponding subsections. Unless stated otherwise, all tests were two-sided with a significance level of 0.05, and corrections for multiple comparisons were applied where indicated. Analyses were performed in Python using PyTorch (2.9.0+cu130), SciPy (1.16.3), statsmodels (0.14.6), pingouin (0.6.1), scikit-learn (1.7.2), and BrainSpace (0.2.1).

### Use of large language models

Large language models were used to assist with drafting and editing the manuscript text. All content was reviewed and verified by the authors, who take full responsibility for the final manuscript.

## Data availability

The HCP data analyzed in this study are available from the Human Connectome Project (https://www.humanconnectome.org/; WU-Minn HCP 1200 Subjects release) upon registration and acceptance of the HCP Open Access Data Use Terms. The ADNI data are available from the ADNI database (https://adni.loni.usc.edu/) upon application and approval under the ADNI Data Use Agreement, which does not permit their redistribution by the authors.

## Code availability

The code used to reproduce all analyses and figures is available at https://github.com/FacuRoffet99/paper-adni-diagnosis-recovery under the MIT license.

## Funding

F.R. receives financial support from a doctoral scholarship from the National Scientific and Technical Research Council (CONICET), Argentina. G.D. and G.P. were supported by Grant PID2024-155136NI-I00 funded by MICIU/AEI/10.13039/501100011033 and by “ERDF A way of making Europe”. G.P. was also supported by Agència de Gestió d’Ajuts Universitaris i de Recerca (AGAUR) research support grant (ref. 2025 SGR 01671) funded by the Department of Research and Universities of the Generalitat of Catalunya. G.D. is also supported by EU Project NEurological MEchanismS of Injury, and Sleep-like cellular dynamics (NEMESIS) (ref. 101071900) funded by the EU ERC Synergy Horizon Europe; and AGAUR research support grant (ref. 2025 SGR 00081) funded by the Department of Research and Universities of the Generalitat of Catalunya. C.D. and F.R. are partially funded by grant PGI 24/k093 of the Science and Technology Office of the Universidad Nacional del Sur.

## Author contributions

F.R., G.P. and G.D. developed the concept. G.M.-V. preprocessed the ADNI neuroimaging data and extracted the regional BOLD time series and structural connectome. F.R. designed and conducted the experiments. F.R. wrote the first draft of the manuscript. C.D. and G.P. supervised the research. All authors reviewed and edited the manuscript.

## Acknowledgments

Data were provided in part by the Human Connectome Project, WU-Minn Consortium (Principal Investigators: David Van Essen and Kamil Ugurbil; 1U54MH091657) funded by the 16 NIH Institutes and Centers that support the NIH Blueprint for Neuroscience Research; and by the McDonnell Center for Systems Neuroscience at Washington University.

Data collection and sharing for the Alzheimer’s Disease Neuroimaging Initiative (ADNI) is funded by the National Institute on Aging (National Institutes of Health Grant U19 AG024904). The grantee organization is the Northern California Institute for Research and Education. In the past, ADNI has also received funding from the National Institute of Biomedical Imaging and Bioengineering, the Canadian Institutes of Health Research, and private sector contributions through the Foundation for the National Institutes of Health (FNIH) including generous contributions from the following: AbbVie, Alzheimer’s Association; Alzheimer’s Drug Discovery Foundation; Araclon Biotech; BioClinica, Inc.; Biogen; Bristol-Myers Squibb Company; CereSpir, Inc.; Cogstate; Eisai Inc.; Elan Pharmaceuticals, Inc.; Eli Lilly and Company; EuroImmun; F. Hoffmann-La Roche Ltd and its affiliated company Genentech, Inc.; Fujirebio; GE Healthcare; IXICO Ltd.; Janssen Alzheimer Immunotherapy Research & Development, LLC.; Johnson & Johnson Pharmaceutical Research & Development LLC.; Lumosity; Lundbeck; Merck & Co., Inc.; Meso Scale Diagnostics, LLC.; NeuroRx Research; Neurotrack Technologies; Novartis Pharmaceuticals Corporation; Pfizer Inc.; Piramal Imaging; Servier; Takeda Pharmaceutical Company; and Transition Therapeutics.

## Competing interests

The authors declare no competing interests.

## Notes

### Competing Interest Statement

The authors have declared no competing interest.

