## Supplementary for "Structural hubs for diagnosis, peripheral regions for recovery: differentiable whole-brain modeling in Alzheimer’s disease"

#### Supplementary methods

##### Participants and groups

This study used human neuroimaging and behavioral data sourced from two independent, large-scale repositories: the Human Connectome Project (HCP) and the Alzheimer's Disease Neuroimaging Initiative (ADNI). All data collection procedures were conducted in compliance with the ethical principles outlined in the Declaration of Helsinki. Written informed consent was obtained from all participants before their inclusion in the studies.

The HCP dataset (https://www.humanconnectome.org/) comprised 970 individuals drawn from the March 2017 public data release. Demographically, the sample consisted of 542 females and 428 males, predominantly encompassing young adults (197 participants in the 22–25 age range, 426 in the 26–30 range, 340 in the 31–35 range, and 7 aged 36 or older). For each subject within this sample, functional data were analyzed across eight distinct experimental groups: a baseline resting-state session and seven task-based groups. These specific tasks (targeting working memory, motor execution, gambling, language processing, social cognition, emotion processing, and relational reasoning) were designed to engage specific cognitive and affective brain networks. Comprehensive methodological details regarding these task designs are provided by Barch et al.[1].

Data used in the preparation of this article were obtained from the Alzheimer's Disease Neuroimaging Initiative (ADNI) database (https://adni.loni.usc.edu/). The ADNI was launched in 2003 as a public-private partnership, led by Principal Investigator Michael W. Weiner, MD. The primary goal of ADNI has been to test whether serial magnetic resonance imaging (MRI), positron emission tomography (PET), other biological markers, and clinical and neuropsychological assessment can be combined to measure the progression of mild cognitive impairment (MCI) and early Alzheimer's disease (AD). For the present study, 299 participants were selected from the ADNI3 phase. In accordance with standardized ADNI clinical criteria, these individuals were categorized into three syndromic clinical groups based on neuropsychological evaluations and functional impairment scores (without secondary stratification by amyloid or tau molecular biomarker positivity): 161 healthy controls (HC; 106 females / 55 males, mean age $70.28 \pm 5.89$ years), 97 subjects diagnosed with mild cognitive impairment (MCI; 46 females / 51 males, mean age $73.78 \pm 6.41$ years), and 41 patients diagnosed with AD (12 females / 29 males, mean age $75.33 \pm 7.17$ years). Detailed guidelines regarding these diagnostic classifications are accessible via the ADNI documentation (https://adni.loni.usc.edu/help-faqs/adni-documentation/).

##### Neuroimaging acquisition

Neuroimaging data for the HCP dataset were collected on a Siemens 3-T Connectome-Skyra scanner. The functional imaging protocol encompassed a 15-minute resting-state session, during which participants fixated on a bright cross against a dark background, alongside task-based assessments. Tasks were distributed across two scanning sessions: one comprising working memory, gambling, and motor tasks, and another containing language, social cognition, relational processing, and emotion processing tasks. The corresponding functional sequence parameters were TR/TE = 720/33.1 ms, flip angle = $52^\circ$, and voxel size = $2 \times 2 \times 2$ mm. Conversely, ADNI imaging data were acquired across multiple sites using 3-Tesla Siemens and GE scanners. Functional data for the ADNI database consisted of resting-state fMRI, collected via 3D echo-planar imaging with parameters TR/TE = 3000/30 ms, flip angle = $90^\circ$, and voxel size = $3.4 \times 3.4 \times 3.4$ mm.

The anatomical backbone of the whole-brain network model, denoted by the structural connectivity matrix $C_{ij}$, was derived from multi-shell diffusion-weighted imaging (DWI). For HCP, DWI acquisition parameters were TR = 5520 ms and voxel size = $1.25 \times 1.25 \times 1.25$ mm. In parallel, diffusion data for the ADNI study were acquired using a multi-shell multiband dMRI sequence with TR = 3400 ms and voxel size = $2 \times 2 \times 2$ mm, with variable b0 images and angular resolutions depending on the scanning site. Baseline group-averaged structural connectomes were generated separately for each dataset using healthy subjects, employing distinct tractography pipelines tailored to the respective data sources. For the HCP dataset, fiber tracts were reconstructed in DSI Studio using a generalized q-sampling imaging approach. To mitigate the incidence of false-positive connections, a tracking algorithm was employed, systematically seeding 200,000 streamlines within a predefined white-matter mask per subject. Conversely, the ADNI structural connectomes were derived using a combination of FSL and MRtrix3 tools[2,3]. Following preprocessing to correct for susceptibility distortions and eddy currents[4,5], fibre orientation distributions were estimated via multi-tissue spherical deconvolution[6]. Whole-brain probabilistic tractography was then executed using anatomically constrained tractography (ACT[7]), generating 5 million streamlines per participant, followed by SIFT2 filtering to optimize the quantitative accuracy of streamline densities. Despite these distinct tractography pipelines, inter-regional connection weights for both datasets were ultimately quantified by registering and applying the same parcellation. Comprehensive documentation regarding data acquisition, subject demographics, and preprocessing pipelines can be accessed via the respective project repositories.

#### Parcellation

A well-established cortical atlas extended with subcortical structures was used to map the neuroimaging data with comprehensive whole-brain coverage. Specifically, the Mindboggle-modified version of the Desikan–Killiany atlas[8] was applied to define the cortical boundaries. This scheme divides the cortex into 62 distinct areas, evenly split with 31 regions in each hemisphere. To this cortical base, 18 subcortical structures (nine per hemisphere) were added, comprising the amygdala, hippocampus, thalamus, caudate, putamen, nucleus accumbens, subthalamic nucleus, and the external and internal segments of the globus pallidus. Yielding a total of 80 regions, this combined parcellation, initially introduced as DK80[9], was projected into the HCP CIFTI *grayordinates* standard space to guarantee accurate spatial registration. Note that this 80-node atlas is also designated as DBS80 in several publications[10–12].

For some analyses, the DK80 cortical ROIs were grouped into seven functional networks based on the Yeo atlas[13]: default, visual, limbic, somatomotor, frontoparietal, ventral attention, and dorsal attention. The purpose of including these functional networks was to provide a more direct analysis of cognitive domains rather than pure anatomical parcellation.

#### BOLD time series extraction

Functional data from HCP were preprocessed using the HCP pipeline, which integrates standard utilities from FSL, FreeSurfer, and Connectome Workbench[14–17]. The core workflow encompassed the mitigation of spatial distortions, head motion correction, bias field removal, and intensity normalization. Functional volumes were subsequently registered to their corresponding T1-weighted structural images and normalized into a 2 mm Montreal Neurological Institute standard space. For the resting-state scans, the FIX artifact removal protocol was additionally applied to regress out motion-induced variance and structured noise using independent component analysis. The fully processed HCP time series were projected into the CIFTI *grayordinates* space.

Conversely, preprocessing for the ADNI functional data was executed using `fMRIPrep` 21.0.1[18]. The anatomical pipeline included intensity non-uniformity correction, skull-stripping, tissue segmentation, and nonlinear spatial normalization to the MNI152NLin2009cAsym template. The functional pipeline applied slice-time correction, estimated head-motion parameters, and co-registered the BOLD volumes to the anatomical reference via boundary-based registration. Denoising was performed following the denoising pipeline implemented in Functional Connectivity Toolbox (CONN[19]), alongside a bandpass filtering ($1 \times 10^{-6}$–0.16 Hz). Nuisance regression removed 24 head motion parameters (3 translations, 3 rotations, their temporal derivatives, and their quadratic terms[20]), aCompCor signals extracted from 10 orthogonal principal components (PCs) obtained separately from the eroded white matter (WM; 5 PCs) and cerebrospinal fluid (CSF; 5 PCs) masks[21], and spike regressors derived from FD ($> 0.5$ mm) and DVARS ($> 3.0$) thresholds[22].

Following dataset-specific spatial processing, average regional BOLD time series were extracted for the 80 regions defined by the DK80 atlas. Regional signals were extracted from the CIFTI files using a custom MATLAB algorithm built around the `ft_read_cifti` function from the Fieldtrip toolbox[23].

Because HCP resting-state scans are considerably longer than task-based scans (1200 vs. at most 405 volumes), they were truncated to their last 400 time points (288 s at TR = 720 ms) to make the conditions comparable in length. The previous 400 time points, which were not used for model fitting, were also retained as an independent segment to use for the within-subject reproducibility benchmark (see Methods). Finally, a sequence of post-processing steps was applied to the BOLD time series of both datasets, including the imputation of missing values, linear detrending, the attenuation of unwanted frequencies via a second-order Butterworth filter, and standardization via z-scoring. The frequency range of 0.008–0.08 Hz was selected, as it is traditionally used to simultaneously attenuate low-frequency signal drift[24] and high-frequency physiological artifacts[25].

#### Clinical cognitive assessments

Cognitive performance and clinical severity within the ADNI dataset were evaluated using two globally validated behavioral assessments: the Montreal Cognitive Assessment (MoCA)[26] and the 13-item Alzheimer’s Disease Assessment Scale-Cognitive Subscale (ADAS-Cog-13)[27].

The MoCA serves as a rapid, highly sensitive screening instrument specifically designed for the detection of mild cognitive impairment and early-stage dementia. Graded on a 30-point scale, it evaluates an array of cognitive domains including executive function, visuospatial skills, naming, short-term and delayed memory, attention, language, abstraction, and orientation. Normal cognitive function is generally indicated by a score of 26 or higher, whereas scores ranging between 19 and 25 are typically indicative of MCI.

The ADAS-Cog-13 provides a more exhaustive, performance-based evaluation. Widely regarded as a gold-standard metric in clinical trials for monitoring disease progression, this assessment operates on a scale of 0 to 85 points. Higher scores denote greater cognitive decline, with scores of 18 or above generally signaling clinically significant impairment. The evaluation encompasses 13 core tasks that test memory, reasoning, spatial orientation, and language capabilities. Additionally, it assesses ideational and constructional praxis, measuring the ability of the subject to execute specific tasks such as addressing an envelope or reproducing geometric designs.

Only clinical scores recorded during the corresponding MRI acquisition phase (ADNI3) were included. The dataset was filtered to retain only baseline or screening visits (e.g., *bl, sc*), ensuring the cognitive evaluations were conducted in close temporal proximity to the imaging sessions. In cases where duplicate test records existed for a single participant, the chronologically earliest visit was chosen. Comprehensive protocols and supplementary information regarding these diagnostic assessments are available via the official ADNI repository (https://adni.loni.usc.edu/help-faqs/adni-documentation/).

#### Functional connectivity matrices

Functional connectivity observables quantify the statistical relationship between brain regions. Static functional connectivity (referred to as FC) was computed as the Pearson correlation between the BOLD signals of each pair of brain regions across the entire recording session. This process produced an $N \times N$ matrix, where $N$ is the number of nodes, capturing the average spatial organization of brain activity. For model fitting, the strict upper triangular elements of the FC matrix were flattened into a vector.

Phase functional connectivity dynamics (referred to as FCD), on the other hand, assesses how these spatial correlations evolve. The procedure for computing FCD is briefly as follows. First, the BOLD signal of each node was transformed using the Hilbert transform to extract its phase. Then, the cosine of the phase difference between every pair of nodes was used to generate a phase interaction matrix (PIM), consisting of a series of $N \times N$ phase coherence matrices, one for each of the $T$ time points. The similarity between these phase coherence matrices was evaluated by calculating the cosine similarity between their upper triangular elements, resulting in a symmetric $T \times T$ matrix that describes the temporal recurrence of whole-brain FC patterns. The strict upper triangular entries of this FCD matrix were pooled into a one-dimensional distribution of recurrence values. For further details, readers are encouraged to consult the work of Cabral et al.[28].

#### Harmonization

Because the ADNI dataset aggregates neuroimaging data from multiple acquisition sites, it inherently contains non-biological variability and scanner-specific biases. These confounding factors were mitigated by applying a data harmonization procedure that preserves true biological variance. Specifically, the widely adopted ComBat algorithm was employed. Originally developed to correct batch effects in genomics[29] and subsequently adapted for neuroimaging[30], ComBat operates within an empirical Bayes framework to effectively regress out site-induced variance[31–33]. Briefly, the algorithm applies a linear shift-and-scale transformation to model residuals to eliminate scanner effects, after which the influence of specified biological covariates is reintroduced.

The harmonization pipeline was executed using the Python `neuroHarmonize` package[34], with its default linear ComBat implementation. Acquisition site was modeled as the batch variable, and age, sex, education level, and clinical diagnosis were preserved as biological covariates, following the procedure of Montaña-Valverde et al.[35]. Because ComBat relies on multiple samples per site for calibration, the three participants from single-subject sites were excluded from model estimation, and their data were kept unharmonized. The model was estimated on Fisher z-transformed FC edges, consistent with the approximately Gaussian residuals assumed by ComBat, and the harmonized values were transformed back to correlations. While FC provides one independent sample per participant, phase interaction matrices contain many temporally autocorrelated time points per participant, so estimating a model on them would treat time points as independent samples and distort the estimated site effects. Because both observables are defined on the same region pairs, the model learned on FC was instead applied, on the same transformed scale, to the phase-coherence values of each time point of the phase interaction matrices, from which FCD matrices were computed. The effect of harmonization on both observables is shown in Supplementary Fig. 6.

#### Brain network model

The computational brain network model consists of 80 interacting macroscopic regions, or nodes, defined by the DK80 parcellation (see “Parcellation”). Interaction between these macroscopic regions is dictated by the empirical structural connectivity matrix, $C_{ij}$. This matrix was normalized to a maximum value of 0.2—a standard convention given that the global coupling factor $G$ acts as the main scaling parameter modulating the structural connectome’s overall impact on local dynamics.

Locally, the dynamic state of each node is mathematically formalized via the normal form of a supercritical Hopf bifurcation[36]. This framework successfully captures the phase transition between noise-driven asynchronous fluctuations and sustained harmonic oscillations. Using Cartesian coordinates, the temporal evolution of any given node $j$ is governed by:

$$\frac{dx_j}{dt} = \left[a_j - x_j^2 - y_j^2\right] x_j - \omega_j y_j + G \sum_i C_{ij} (x_i - x_j) + \sigma \eta_j(t), \tag{1}$$

$$\frac{dy_j}{dt} = \left[a_j - x_j^2 - y_j^2\right] y_j + \omega_j x_j + G \sum_i C_{ij} (y_i - y_j) + \sigma \eta_j(t), \tag{2}$$

where $\eta_j(t)$ constitutes an additive Gaussian noise component with standard deviation $\sigma = 0.01$. The global coupling factor, $G$, uniformly weights all structural connections across the model.

A critical phase transition occurs at the bifurcation point $a_j = 0$. In the subcritical regime ($a_j < 0$), the node rests at a stable fixed point ($x_j = 0, y_j = 0$), yielding a noisy, low-amplitude baseline activity profile driven by additive noise. In the supercritical regime ($a_j > 0$), the node transitions to sustained limit-cycle oscillations with an intrinsic frequency of $f = \omega_j/2\pi$. Thus, the local bifurcation parameter $a_j$ dictates the specific dynamical signature of each region. The optimization of these regional control parameters and the global coupling factor enables the computational model to reproduce a variety of functional brain states. On the other hand, the intrinsic frequencies $\omega_j$ were set to the group-averaged peak frequency of the narrowband empirical BOLD signals for each brain region (derived from rest scans in HCP and from healthy controls in ADNI) and were held identical across all subjects and groups. For measurable output, the simulated proxy for the regional BOLD signal was extracted directly from the $x_j$ variable.

Inter-regional communication relies on a common linear difference scheme. This formulation is rooted in the weakly coupled oscillator approximation, which assumes that inter-node coupling is sufficiently weak so as not to disrupt the fundamental periodic nature of the individual regions.

### Supplementary figures

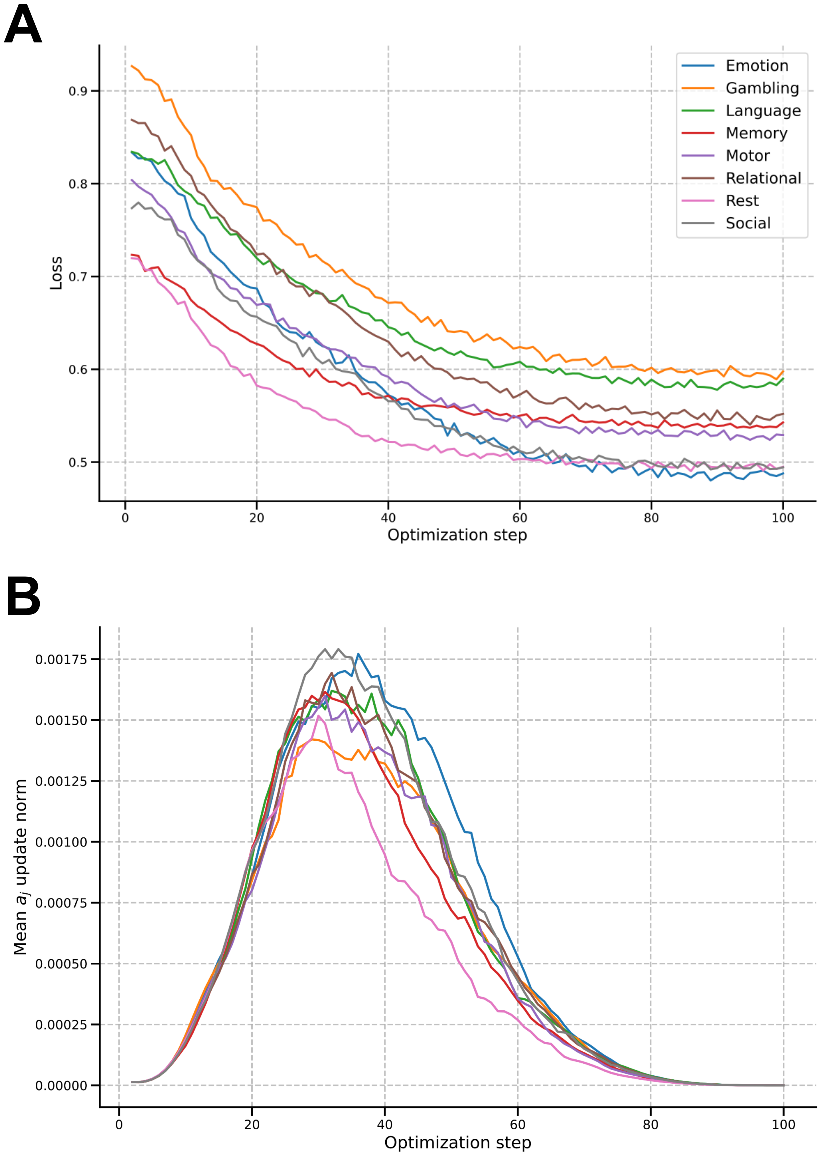



**Supplementary Figure 1.** **Convergence dynamics of the heterogeneous and individual-level optimization strategy across HCP groups.** Optimization trajectories evaluated over 100 steps for a representative batch of 12 subjects across the resting state and all seven cognitive task conditions. (A) Trajectories of the mean composite loss function. (B) Trajectories of the mean squared regional bifurcation parameter update norm.

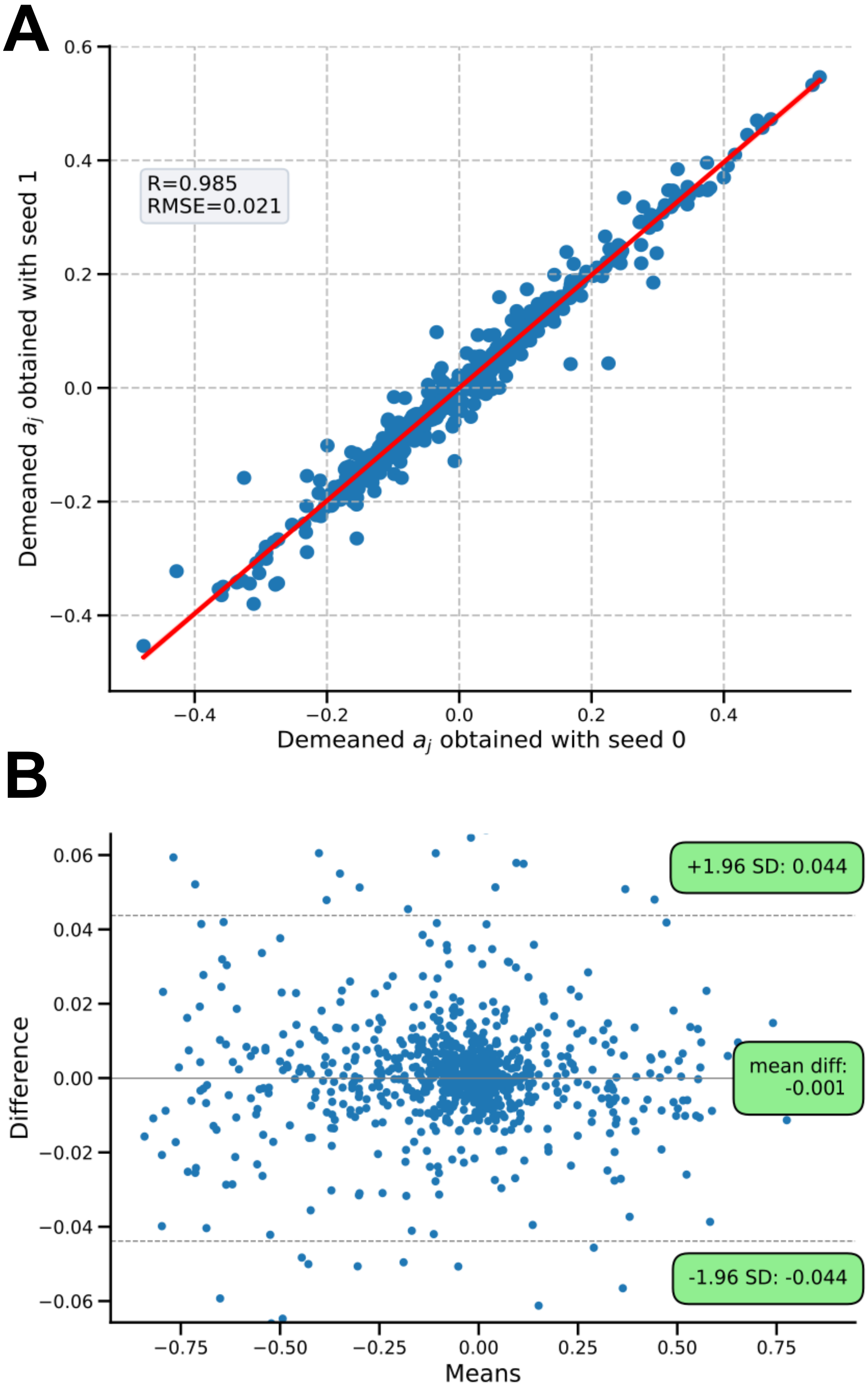


**Supplementary Figure 2.** **Stochastic seed reproducibility of strategy 4 optimization.** Evaluation of parameter stability across two independent random seed initializations (seed 0 vs. seed 1) during strategy 4 optimization for a batch of 12 subjects (960 paired parameter values across 80 regions). (A) Scatter plot comparing final regional bifurcation parameters ($a_j$) obtained with seed 0 (x-axis) versus seed 1 (y-axis), expressed as deviations from the across-subject regional mean. The red line indicates the least-squares linear fit, with the shaded band showing its 95% confidence interval. (B) Bland–Altman plot of the raw parameters, depicting the differences (seed 0 − seed 1) against the mean values of the two seed runs.

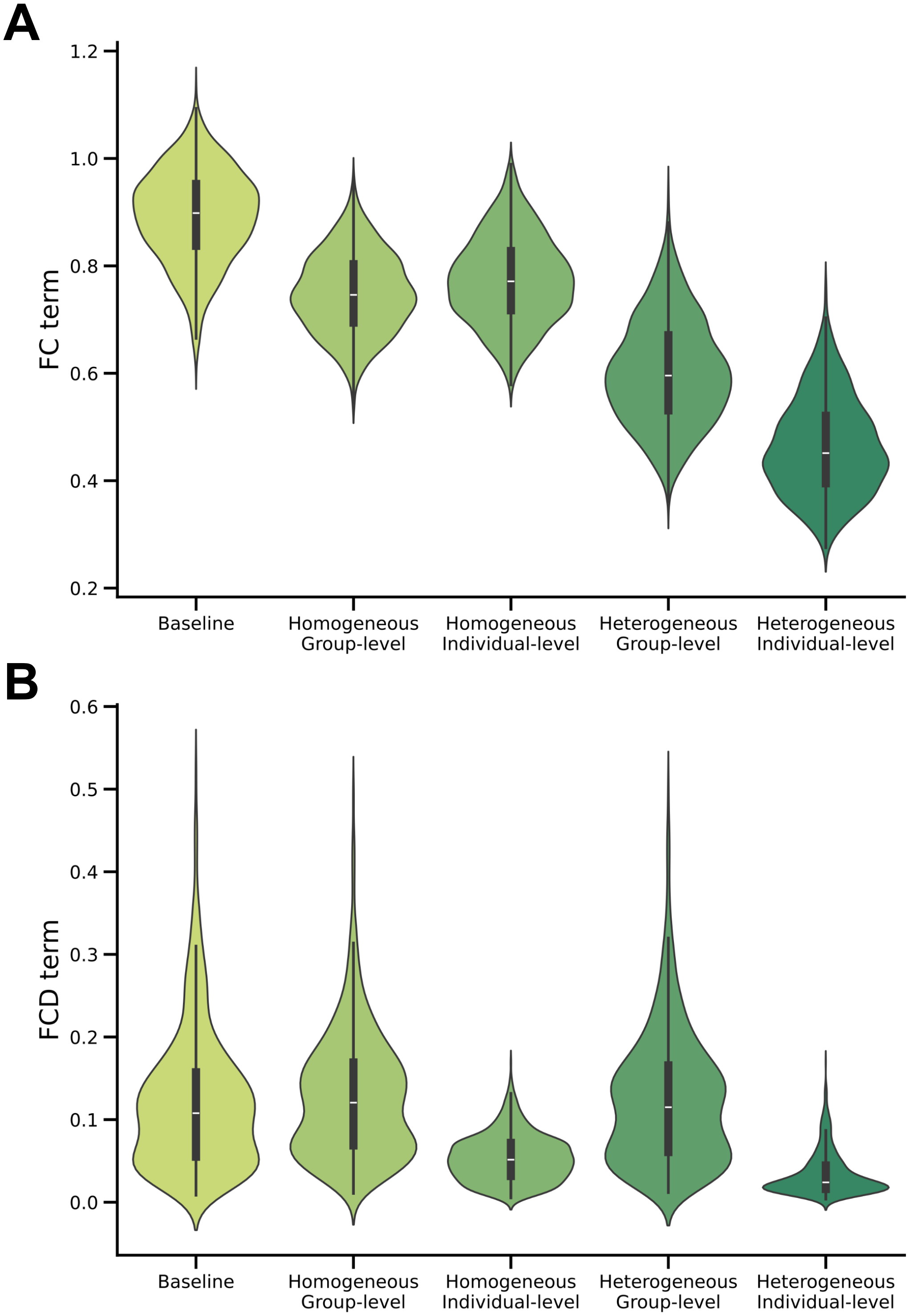


**Supplementary Figure 3.** **Decomposition of the composite loss across optimization strategies.** Individual-level distributions of (A) the FC term ($1 - R$) and (B) the FCD term ($D_{\mathrm{W}}$) of the composite loss for the HCP resting-state subjects, for the baseline and strategies 1–4 (left to right). Inner box plots indicate the median and interquartile range; lower values indicate a better fit.

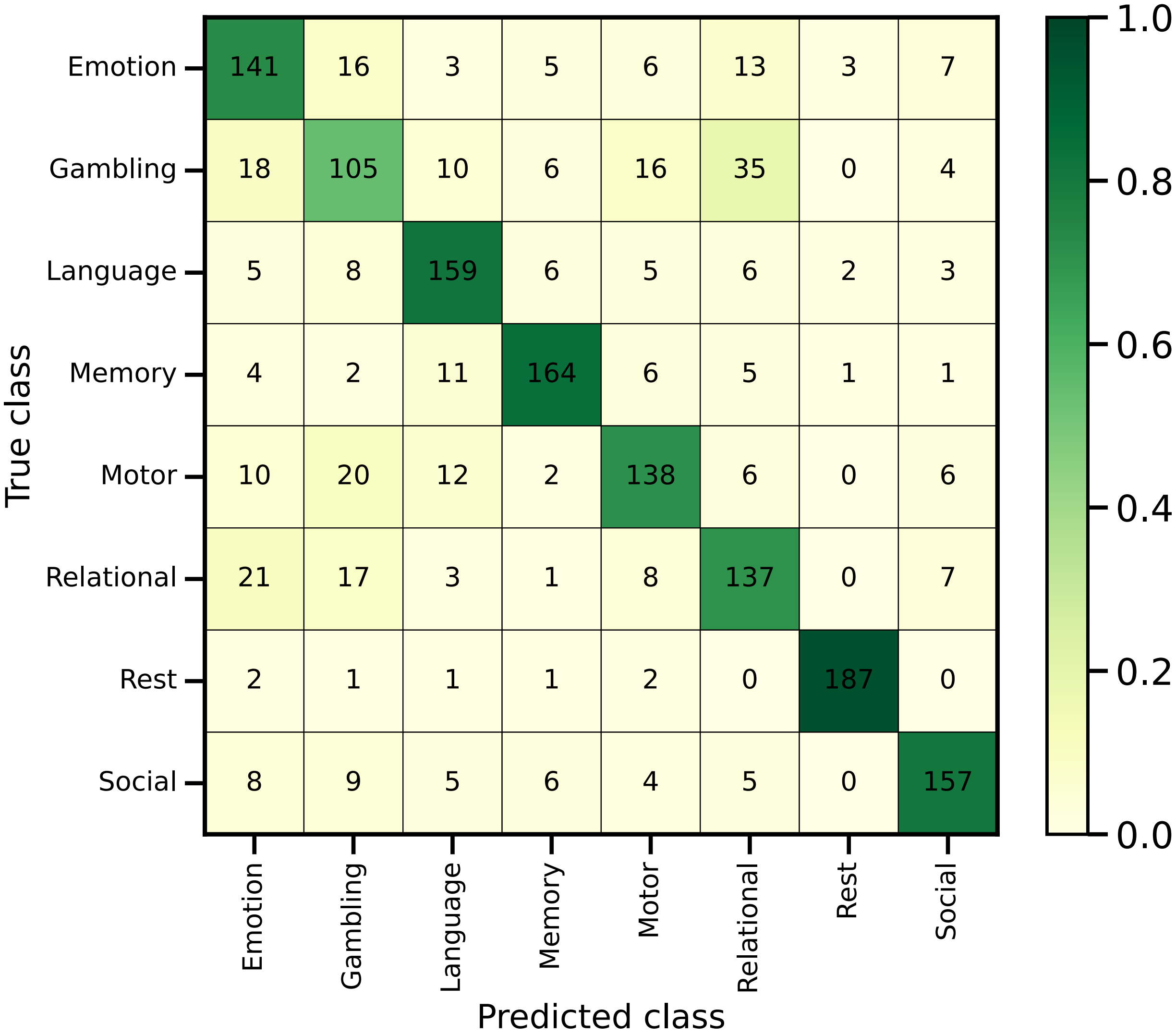


**Supplementary Figure 4. Individual-level classification of groups using the optimized Hopf model parameters.** Confusion matrix from linear SVM predictions on the held-out test set for the 8-class classification task. Raw prediction counts are provided within each cell. Background colors are row-normalized to depict the recall for each respective true class, where higher recall values map to darker shades of green. Accurate predictions fall along the diagonal.

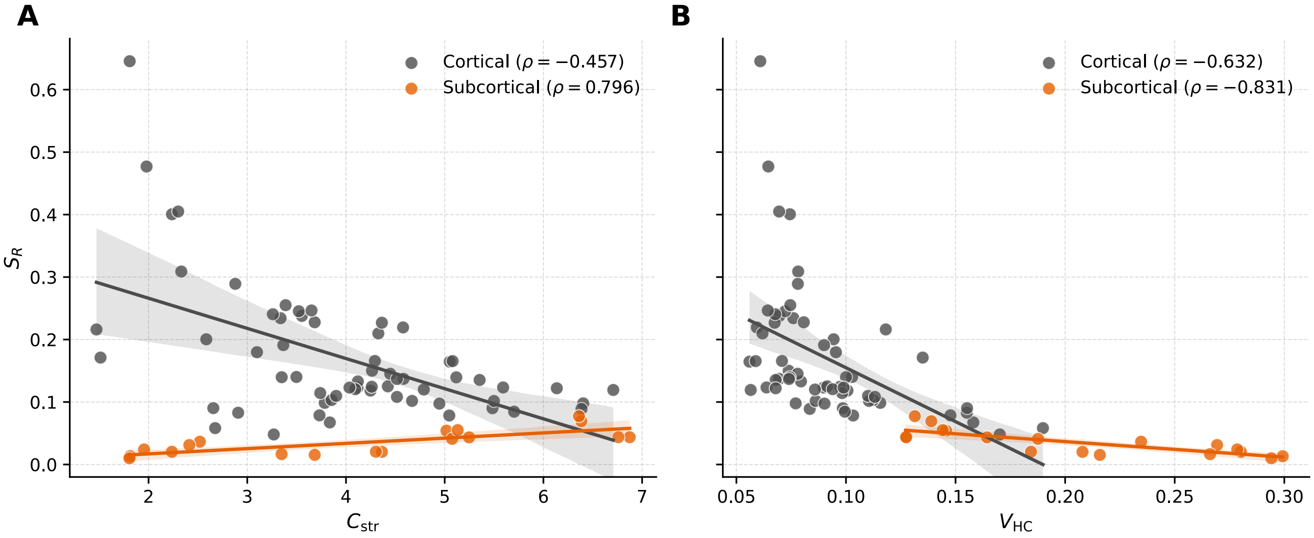


**Supplementary Figure 5. Cortical and subcortical recovery scores as a function of structural strength and parameter variability.** Recovery scores ($S_{\text{R}}$) plotted against (A) structural strength ($C_{\text{str}}$) and (B) parameter variability ($V_{\text{HC}}$), separately for cortical ($n = 62$) and subcortical ($n = 18$) regions. Lines with shaded bands indicate linear fits with 95% confidence intervals, shown for visualization; legends report Spearman correlations. Subcortical regions combine low recovery scores with high parameter variability, and their positive association with structural strength vanished after controlling for parameter variability (partial $\rho = -0.100$), masking the negative association observed across cortical regions when all 80 regions are pooled.

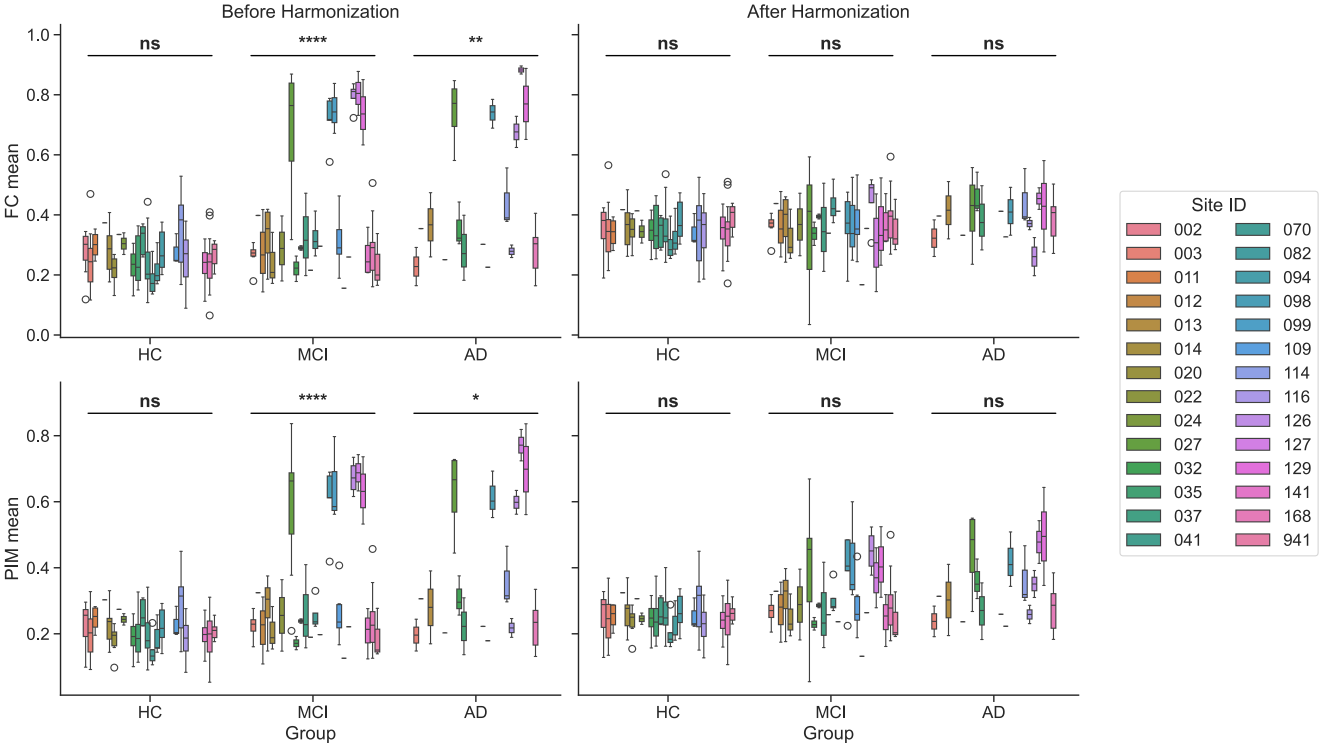


**Supplementary Figure 6.** **Effect of ComBat harmonization on site-related variability in the ADNI dataset.** Subject-wise mean of the static FC (top) and of the phase interaction matrices (PIM; bottom), before (left) and after (right) harmonization, shown for each diagnostic group and colored by acquisition site. Differences across sites within each group were assessed using Kruskal–Wallis tests: * for $p < 0.05$, ** for $p < 0.01$, *** for $p < 0.001$, **** for $p < 0.0001$; ns, not significant. Participants from single-subject sites ($n = 3$), which were not harmonized, are not shown. HC: healthy controls; MCI: mild cognitive impairment; AD: Alzheimer's disease.

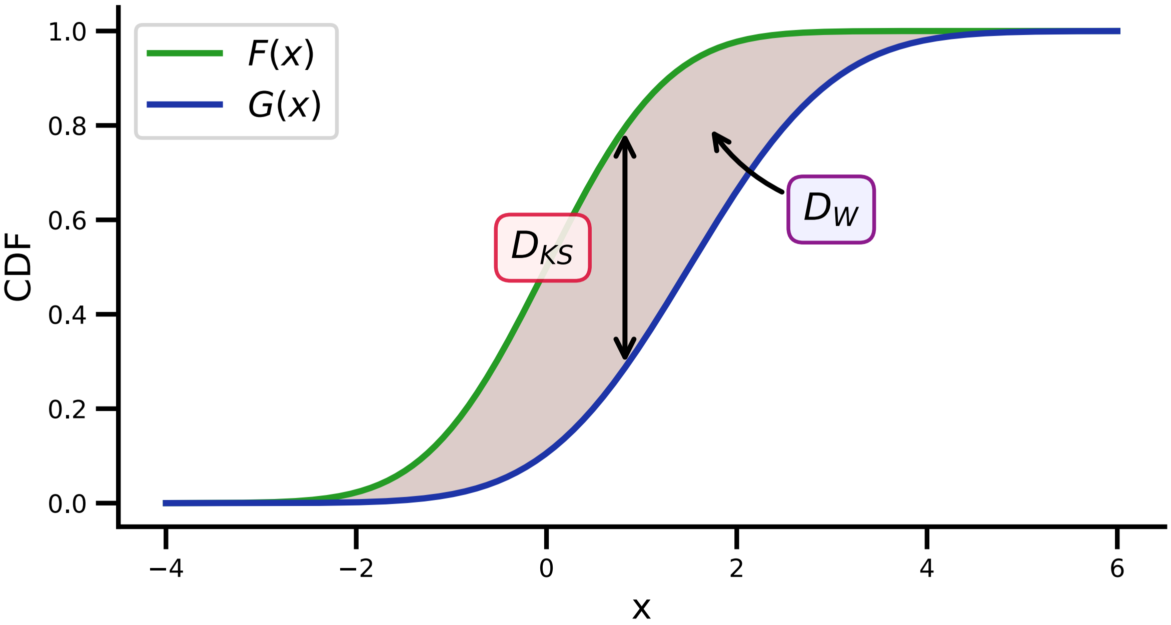


**Supplementary Figure 7.** **Comparison of distance metrics for cumulative distribution functions.** The Kolmogorov–Smirnov distance $D_{\mathrm{KS}}$ isolates the maximum point-wise vertical difference between CDFs, whereas the Wasserstein distance $D_{\mathrm{W}}$ integrates the total absolute difference between them.
